# Learning cellular perturbation responses as conditional dynamics

**DOI:** 10.64898/2026.12.04.771522

**Authors:** Yuhao Yang, Qirong Yang, Yucheng Guo, Xiao Chen, Yunfan Liu, Xiaoming Zhang, Lecheng Zhang, Kai Yu, Yeping Zhao, Zelin Zang, Stan Z. Li

## Abstract

Transcriptomic screens record chemical and genetic perturbations as differences between treated and untreated cells at matched time points, yet both populations evolve continuously while few time points are sampled. Because untreated controls drift reproducibly and each perturbation drives cells along a distinct trajectory, earlier controls cannot serve as references at later time points. Here we formulate perturbation response prediction as conditional dynamics and present Kairos, which learns a continuous-time vector field for each condition, perturbed or unperturbed, from unpaired snapshots through shared directed gene–gene interactions. Integrating these fields forecasts treated and untreated states at unsampled times, with or without a contemporaneous control. With perturbations and target times withheld together in chemical screens and simulated gene knockouts, Kairos outperforms published predictors, preserving programmes that distinguish drug mechanisms and resolving lineage-specific responses. Interaction flow separates the directed edges driving control drift from those mediating perturbation responses, nominating regulatory routes for genetic validation.

## Introduction

High-throughput transcriptomic screens now measure cellular responses to thousands of chemical and genetic perturbations, as bulk expression signatures across cell lines[1, 2] and as single-cell profiles of pooled CRISPR and chemical screens[3–7]. A cellular response to perturbation is a dynamical process that unfolds over time. Each perturbation reshapes the Waddington landscape[8, 9], altering the dynamics that govern how cells move through expression space; in landscapes fitted to differentiating stem cells, signals reshape the terrain and thereby the fates that cells reach[10]. Where perturbed cells go depends on the state from which they start, as when a drug converts a pre-existing transcriptional state of melanoma cells into stable resistance[11]. Because sequencing is destructive, this progression cannot be tracked within the same cells. Screens therefore record a response as the difference between perturbed and untreated cells sampled at the same time point, typically at one or a few time points after treatment, and the trajectory between and beyond those measurements remains unobserved.

Perturbation-response models generalize these matched-time differences to unmeasured conditions. Autoencoder models such as scGen and CPA transfer responses across cell types and perturbation combinations seen during training[12, 13]; ChemCPA and PRnet reach unseen compounds through molecular structure[14, 15]; GEARS and related models reach unseen perturbations through gene-relationship graphs or learned representations[16–18]; and distributional models such as CMonge and STATE predict entire perturbed cell populations[19–21]. Two assumptions characterize this family. First, untreated dynamics are not modelled: the control at the target time point is taken as given, either as the input from which perturbed states are generated or as the reference that defines the response. Second, where time is modelled, it enters as a scalar input rather than as an evolving state, as a continuous covariate in CPA[13] or an exposure coordinate alongside dose in XPert and ExPO[22, 23], so that each query time is mapped directly to an output.

Models of cellular dynamics, in contrast, represent time as a continuous process. From population snapshots, optimal transport and neural differential equations learn the motion that carries a population from one sampled time point to the next and generate states at unsampled time points, as in scNODE and scDiffEq[24–30], related models extend a measured time series to unmeasured times[31], and RNA velocity estimates local motion from transcript splicing kinetics[32, 33]. Coupling these dynamics to gene regulation enables in silico perturbation: Dynamo extracts regulatory effects from the Jacobian of its vector field, and CellOracle and RegVelo simulate a genetic knockout by setting the expression of its target gene and propagating the change through a gene regulatory network[34–36]. Two features characterize these approaches. First, the learned dynamics form a single landscape, that of unperturbed cells or of one measured series, and a simulated perturbation moves cells within this landscape without changing it. Second, perturbations enter at known regulatory nodes, as edits of specific target genes, so a compound with no single target to edit has no representation.

Forecasting responses at unsampled time points requires describing how both untreated and perturbed populations evolve over time. In a screen, untreated cells drift reproducibly between sampled time points, in directions that can depend on the state they occupy, while each perturbation reshapes the landscape governing treated cells. Without a model of control dynamics, perturbation-response predictors lack a target-time reference when no control is measured, because an earlier control, or one projected from the measured times, need not follow drift that depends on cell state. Mapping scalar time directly to responses is, moreover, poorly constrained by the few time points a screen samples and cannot carry a forecast forward from earlier observations. Unseen perturbations, in turn, have no measured time series to fit, and how they reshape cellular motion lies beyond frameworks built on a single landscape and node-level edits. We therefore formulate perturbation response prediction as conditional dynamics: every condition, treated or untreated, defines its own continuous-time vector field over expression space, the perturbation acts on the field itself, and the untreated control trajectory becomes a model output.

Here we present Kairos, a perturbation-conditioned model of cell-state dynamics that implements this formulation. In Kairos, each perturbation defines its own continuous-time vector field, and untreated cells evolve under the zero-perturbation field, so a single model forecasts both treated and untreated cell states, and thus the perturbation response, at any time point. All condition-specific fields share one parameterization through directed gene–gene interactions learned from unpaired population snapshots. Within this parameterization, an unmeasured compound is encoded by its molecular descriptor and starts from the measured responses of chemically related training compounds, whereas a genetic knockout acts directly at its target gene.

Across bulk and single-cell chemical screens, we first show that both untreated controls and treated populations change reproducibly between sampled time points along condition-specific trajectories. When perturbations and target time points are withheld together in these chemical screens and in simulated genetic knockouts, Kairos outperforms published perturbation predictors in two evaluation settings: forecasting absolute transcriptional states without a contemporaneous control, and predicting responses anchored to a measured control. These forecasts preserve transcriptional programmes that distinguish drug mechanisms of action and resolve lineage-specific responses within heterogeneous populations. Finally, because all cross-gene influences pass through the learned directed interaction matrix, we introduce interaction flow, an attribution that traces each forecast to specific directed gene–gene edges and separates edges driving control drift from those mediating the perturbation response. These attributions are faithful to the fitted model and agree with simulated regulatory networks and annotated physical interactions, nominating specific regulatory routes, such as DNA-damage genes under topoisomerase inhibitors[37] and *CDKN1A* under nutlin-3[38], for targeted genetic validation.

## Results

### Treated and untreated cells change along condition-specific courses

Treated and untreated populations both change between the times a screen samples (Fig. 1a,b). A treated population’s change between two times has two parts, the drift of the untreated control and the change in the response, and we measured each directly in bulk and single-cell screens. In the LINCS L1000 atlas[2], we compared DMSO control plates within and across exposure times; subtracting the spread between plates at the same time leaves a noise-corrected drift energy that is zero when controls do not move. Between 6 and 24 h it was 0.318–0.500 across MCF7, A549 and VCaP cells, above the range produced by permuting time labels in every line, and 19 Hallmark[39] and 12 PROGENy[40] programmes drifted in at least two of the three lines (Fig. 1c,d). The drift was also shared across experiments: the mean control change of the other projects predicted a held-out project’s late controls better than assuming no change (Fig. 1c, Extended Data Fig. 1 and Supplementary Table 1). Control drift is therefore a reproducible property of the assay. Its direction, moreover, depends on the state the cells occupy. In the Parse-Epi single-cell screen, Parse Biosciences’ epigenetic drug time course (parsebiosciences.com), which separates A549-like and THP-1-like lineages, the proliferation programmes of DMSO controls (E2F targets, G2/M checkpoint and mitotic spindle) declined between 6 and 48 h in A549-like cells and increased in THP-1-like cells (Fig. 1j and Supplementary Fig. 1d,e), so the same untreated condition moves differently from different starting states.

**Figure 1.**
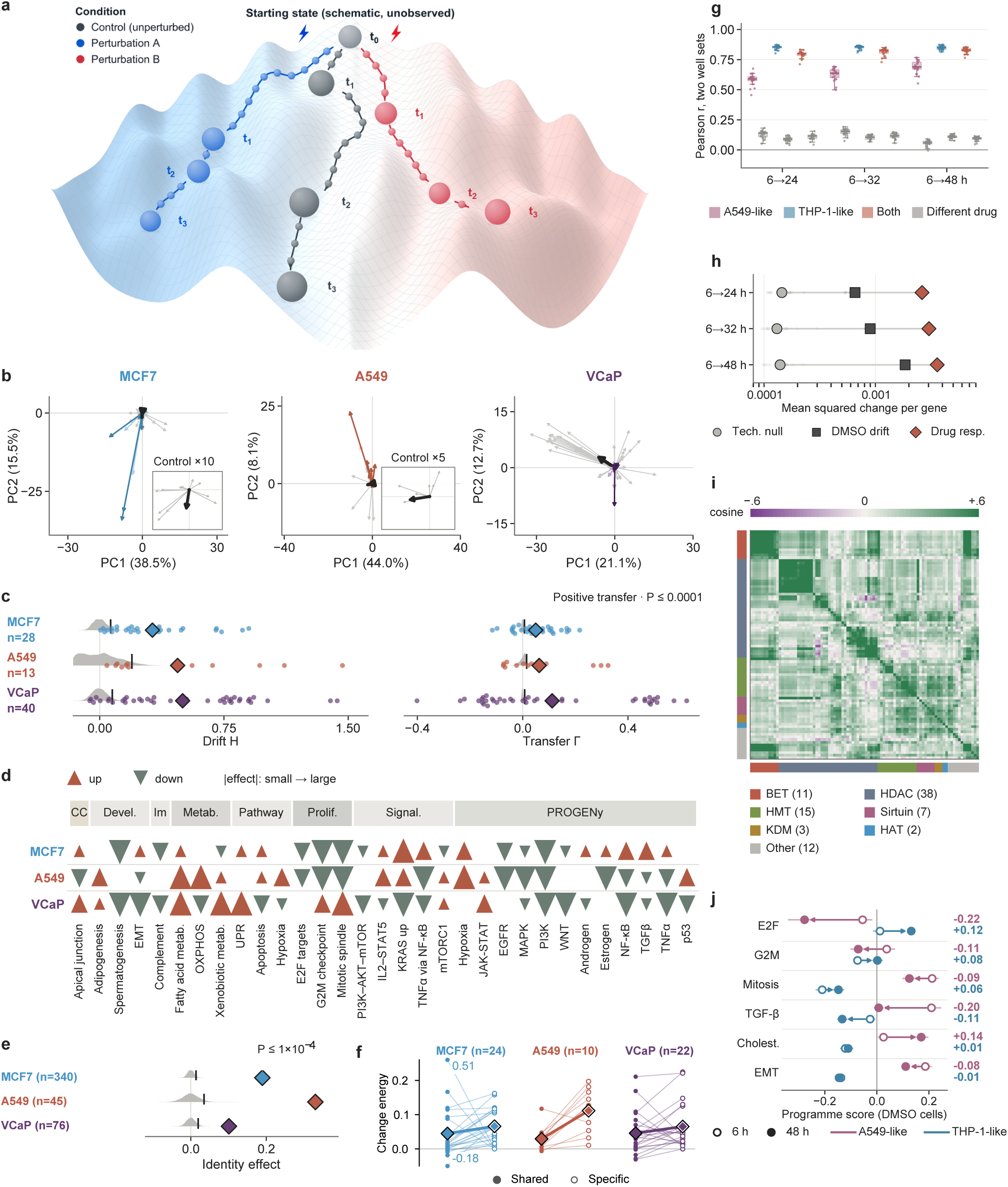
| **Untreated controls drift reproducibly and drug responses follow compound-specific courses. a**, The schematic separates treated-state change into control drift and response change. The response arrow connects the same-time population means. **b**, LINCS L1000 control displacement and responses to 12 compounds in principal-component space. Grey arrows show project displacements from 6 to 24 h and black arrows their means; light and dark colours mark responses at 6 and 24 h. Insets magnify MCF7 and A549 control displacements *×*10 and *×*5. **c**, L1000 control drift is measured by noise-corrected energy *H* and cross-project transfer gain Γ. Diamonds show means across MCF7, A549 and VCaP projects (*n* = 28, 13 and 40, respectively). Grey distributions show 9,999 plate-level time-label permutations; lines mark their 95th percentiles (Methods). **d**, The plot shows 19 Hallmark and 12 PROGENy programmes with drift in at least two lines (Benjamini–Hochberg *q <* 0.05). Triangle orientation and area indicate direction and magnitude. **e**, The identity effect is the cross-project correlation gain for the same compound over matched alternatives after detrending (*n* = 340, 45 and 76, respectively). Grey distributions show the permutation null. **f**, Shared (filled) and compound-specific (open) change energy, joined per project (*n* = 24, 10 and 22, respectively). Diamonds show means; off-axis values are labelled. **g**, Parse-Epi response changes correlated between well halves; grey marks different entries. Boxes span the interquartile range across 20 splits; whiskers extend to 1.5 times that range. **h**, Response change, control drift and technical noise are shown as per-gene energies. Symbols show split medians. **i**, The heat map shows cosine similarities of 6–32 h response changes. Rows and columns are grouped by target class. **j**, Six control programmes are shown by lineage. Points and bars show means and s.d. across eight DMSO entries at 6 and 48 h; numbers give the mean 6*→*48 h shift.

The response term carried a temporal signal specific to the compound. In L1000, after each project’s common 6→24 h change was removed, the same compound’s response change agreed across independent projects more closely than the changes of different compounds matched for plate layout (correlation gain 0.101–0.330; Fig. 1e). Splitting replicate wells into halves, whose technical noise is independent, separated a compound-specific change energy from the trend shared by all compounds (Fig. 1f). The single-cell screen resolved the same structure within lineages. Parse-Epi distributes each compound across 24 barcoded wells, so its response change can be measured twice, in disjoint halves; the two estimates correlated at 0.800–0.829, against about 0.1 for different drugs (Fig. 1g), and the response-change energy was 1.9–4.0 times the control drift over the same intervals (Fig. 1h). Compounds that share a target changed together: the response changes of BET bromodomain inhibitors[41] were coherent from 6 to 32 h (Fig. 1i). The response therefore follows a course specific to the perturbation, larger than the control drift over the same intervals.

Forecasting a treated state at an unmeasured time therefore requires a trajectory for each condition, the untreated control as well as the treated population.

### One conditioned field generates untreated and perturbed populations

Kairos describes how cell states change with a vector field *f* (*x*, *p*): for an expression state *x*, the field returns the rate at which each gene’s expression changes, and integrating it over time carries the state forward. The perturbation *p* is an input to the field, so each perturbation has its own field and landscape, and untreated cells follow the field of zero perturbation, *f* (*x*, 0) (Fig. 2a). Two choices give the field this form. A perturbation changes how cells move, as the perturbation-specific courses of the previous section imply, so it enters the field itself. Treated and untreated cells of one assay share one regulatory system, so the control is the zero-perturbation condition of the same model. Each population is integrated from its start state through the field of its own condition, and the predicted response is the difference between the two integrated conditions. Existing predictors take the control at the target time as an input, whereas Kairos generates it together with the treated population (Methods).

**Figure 2.**
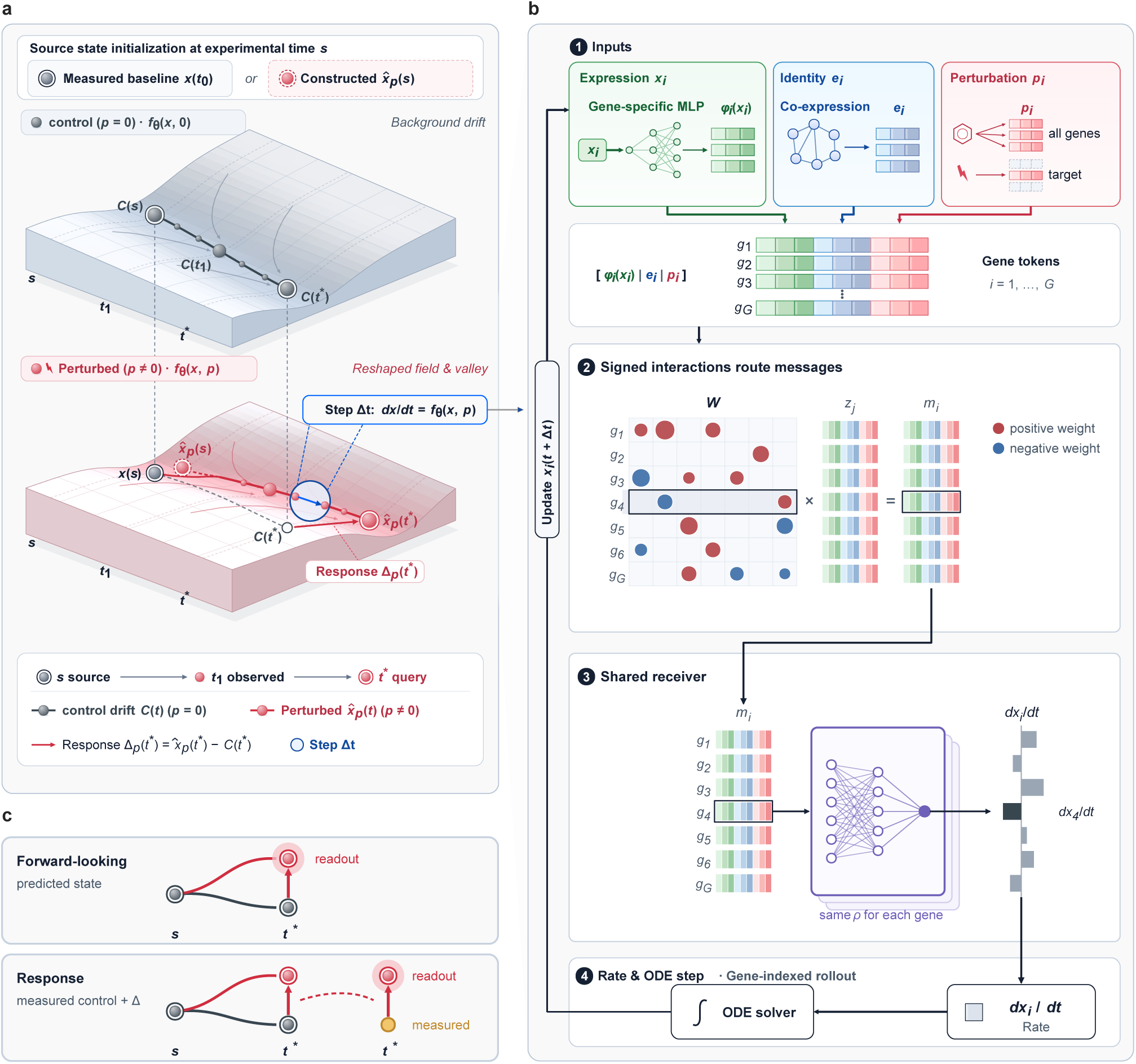
| **Kairos generates untreated and perturbed trajectories from perturbation-conditioned vector fields. a**, Kairos advances untreated and treated populations from their start states, each in the field of its own condition: zero perturbation (*p* = 0) and one perturbation (*p* ≠ = 0), generated by one model. The gap between the trajectories at the query time is the predicted response. Source icons distinguish an observed start from a constructed start retrieved for an unmeasured compound (Methods). **b**, Gene expression with its gene-specific encoding, gene identity and perturbation features form messages. The signed matrix *W* routes these messages between genes (circle size, *|W_ij_ |*; colour, sign), and one receiver shared by all genes converts each gene’s message into its velocity, shown for *g*_4_; the entries are illustrative. The input icons distinguish features supplied to all genes for a compound from those supplied at the target for a knockout. **c**, The two readouts use the same predicted trajectories and the same predicted response (red arrow). The forward-looking readout (top) takes the predicted treated state at the target time, without target-time measurements. The response readout (bottom) applies the same predicted response to the measured target-time control (amber). Halos mark the readout; rings mark predicted states, as in panel a. Both readouts are scored against measurements using the measured control as the response reference (Methods).

The field is parameterized through gene–gene interactions (Fig. 2b). Each gene has its own encoder, because genes respond to the same input with different expression–response curves. A signed interaction matrix *W* routes the encoded messages between genes and is the single path through which one gene influences another, which gives the field an interaction backbone that can be read out. A receiver shared by all genes combines the routed messages with perturbation features and gene identities into each gene’s rate of change, which keeps its size independent of the number of genes. Chemical and genetic perturbations enter through the same interactions, as in graph-based perturbation models[16]: a knockout acts at its target gene and spreads along that gene’s edges in *W*, and a compound embedding enters every gene scaled by its incoming weights.

Each forecast starts from a state at the nearest visible time not later than the query (Fig. 2a). Measured perturbations start from their own observations and simulated knockouts from a shared unperturbed population at time zero. An unmeasured compound has no observation of its own, so it starts from the visible control plus the measured responses of chemically related training compounds, weighted by molecular similarity. Training compares predicted and measured populations of both conditions by energy distance[42], which needs no paired cells and serves bulk and single-cell data alike. The control term teaches the field how untreated cells change, and the treated term teaches it how perturbations alter that motion.

One fitted model gives two readouts (Fig. 2c). The *forward-looking readout* predicts the absolute treated state from visible times alone, so it uses both the predicted control and the predicted response and tests whether the model can generate the reference. The *response readout* replaces the predicted control mean with the measured target-time control mean, which leaves the response term and isolates the matched-time response contrast where that reference exists. The benchmarks that follow withhold perturbations and times together and score both readouts.

### Forecasting bulk transcriptional responses for unmeasured compounds and times

The full task was tested first on L1000, profiled at 6, 24 and 48 h, in its most demanding form, the double hold-out, in which a compound and an exposure time are withheld together so that neither the response nor its untreated reference has been measured. The 269 parent compounds profiled in MCF7 and A549 cells were divided into four folds, and either 24 h, between the measured times, or 48 h, beyond them, was withheld (Fig. 3a; Methods). Kairos was compared with five published perturbation predictors, PRnet, CMonge, ChemCPA, STATE and ExPO[14, 15, 20, 21, 23], each of which received a control projected linearly from the visible times wherever it requires one, and with three simple baselines: a multilayer perceptron (MLP)[43], a time-aware ridge regression (LinearTime) and the training-set mean (Train Mean)[44, 45].

**Figure 3.**
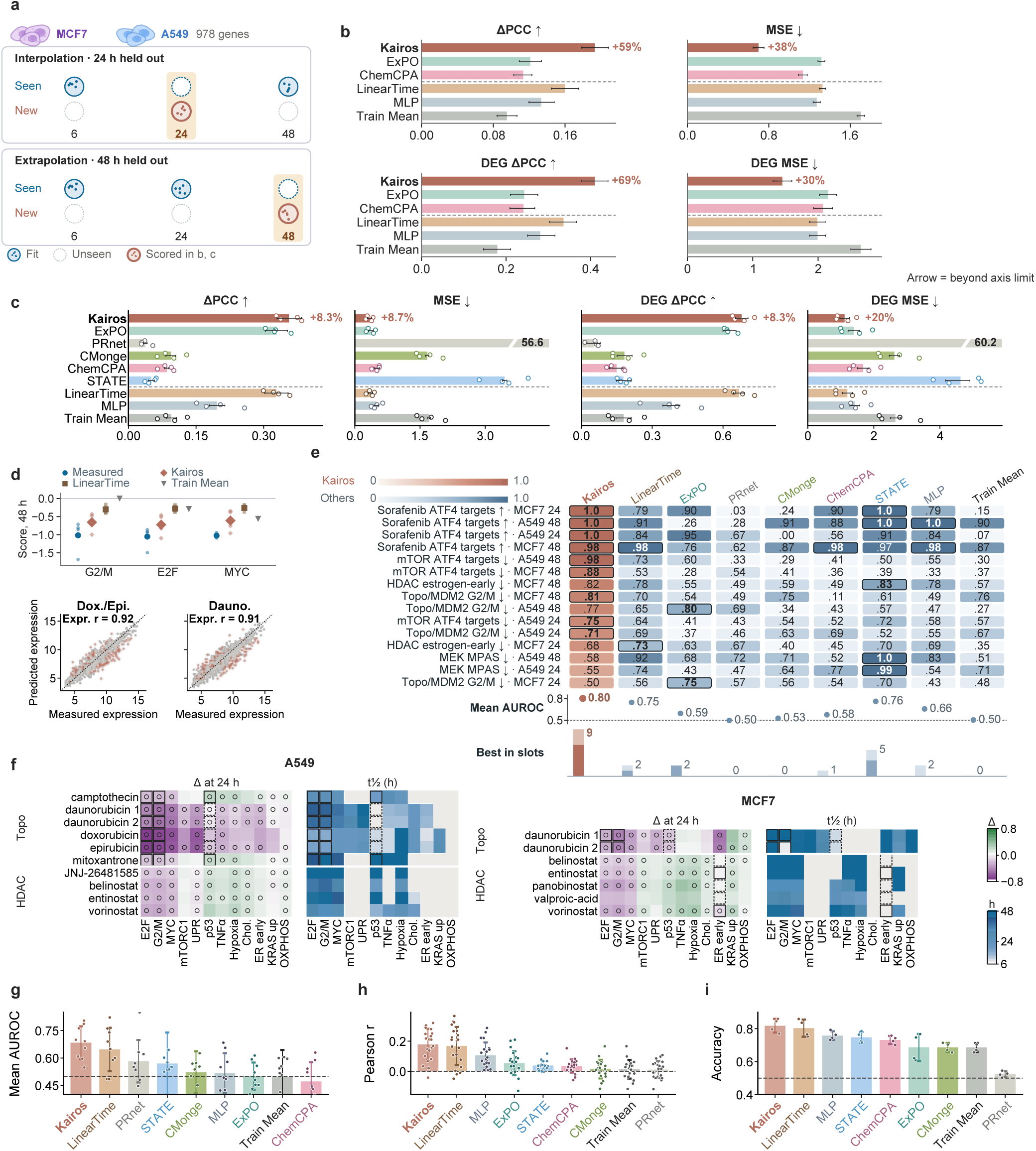
| **Kairos forecasts bulk responses to unmeasured compounds and retains drug-class programmes. a**, The LINCS L1000 design partitions 269 parent compounds into four folds across MCF7 and A549. Timelines distinguish 24 h interpolation from 48 h extrapolation; colours mark fitting data and the hold-out queries (*n* = 2,931 parents for time hold-out). **b**, Forward-looking ΔPCC and MSE for 978 landmarks and for differentially expressed genes (Benjamini–Hochberg *q <* 0.05; Methods). Published predictors (ExPO and the strongest other) lie above the dashed line, simple baselines below; controls are projected as required. Red labels give the lead over the strongest published predictor; error bars show 95% bootstrap intervals. Extended Data Fig. 2 shows all methods, Supplementary Fig. 5 the variants. **c**, The response readout shows all methods with measured controls. Points show strata; arrows mark off-scale values. **d**, Measured and forecast 48 h G2/M, E2F and MYC responses of A549 topoisomerase inhibitors (response readout). Large symbols average four parents; small symbols show single parents. Scatter points show absolute expression of 978 genes with Pearson Expr. r; red, the 100 with the largest measured response (Extended Data Fig. 3a). **e**, Programme scores rank compounds by mechanism in 15 slots with measured AUROC *≥* 0.80. Colour shows AUROC; outlines mark the best score, including ties. Lower rows show mean AUROC and wins (Supplementary Fig. 2). **f**, The response-readout atlas shows topoisomerase and HDAC inhibitor responses at 24 h and half-change times. Rings mark measured-sign agreement, solid or dashed frames mark expected-sign agreement in the majority or minority of seeds, and grey marks below-threshold timing entries. **g–i**, Forecasts are scored by mechanism AUROC, sci-Plex3 transfer ΔPCC and next-step direction accuracy. Bars show means; points are nine modules, 21 shared parents or four cell line–time strata. Dashed lines mark chance AUROC, zero correlation and chance direction accuracy.

Each readout was scored by the quantity that matches what it predicts. The forward-looking readout outputs an absolute state, so its primary measure is the mean squared error of that state (MSE); the response readout outputs a response relative to a measured control, so its primary measure is ΔPCC, the gene-wise correlation between predicted and measured responses. Both readouts are reported on both measures, together with DEG versions restricted to each compound’s significantly differentially expressed genes, where most of a response is concentrated.

Without any measurement at the target time, Kairos was the most accurate method on all four measures (Fig. 3b and Extended Data Fig. 2a). Its state MSE was 0.699, against 1.135 for the strongest published predictor, ChemCPA, and 1.271 for the strongest simple baseline, the MLP.

With the measured control supplied, Kairos remained first on all four measures (Fig. 3c), with a ΔPCC of 0.356 against 0.329 for ExPO and 0.328 for LinearTime.

The double hold-out combines two problems, placing an unmeasured compound and carrying it to an unmeasured time, and the two can be tested separately (Fig. 3a). In the compound hold-out, which isolates the retrieved start state, Kairos reached ΔPCC 0.357 against 0.273 for ExPO; in the time hold-out, which isolates integration through the field, it reached 0.194 against 0.097 for CMonge (Extended Data Fig. 2b). Each component improved on the published predictors and the simple baselines.

### Forecasts retain the programmes that distinguish drug classes

Topoisomerase inhibitors, including camptothecin and the anthracyclines doxorubicin and daunorubicin, are among the most widely used anticancer drugs; by trapping topoisomerase–DNA complexes they damage DNA[37], after which p53 represses cell-cycle genes through p21 and the DREAM complex[46, 47]. This suggests an expected, context-dependent programme response, which makes the class a test of whether a forecast made without the compounds and without the target time recapitulated expected pathway-level dynamics. In A549 cells, the four parent compounds of this class in the test set (camptothecin, daunorubicin, mitoxantrone and doxorubicin) were withheld from training.

Trained without these compounds and without any 48 h data, Kairos forecast repression of the G2/M checkpoint, E2F target and MYC target programmes at 48 h for every one of the four compounds under the response readout. The forecasts were closer to the measurements than those of the strongest simple baseline, LinearTime, and of Train Mean (Fig. 3d), and across all 978 landmark genes, predicted and measured absolute expression of the four compounds correlated at 0.83–0.92 (Extended Data Fig. 3a).

A forecast that is useful for prioritizing compounds should also identify the mechanism a compound acts through. We assessed this on mechanism–cell line–time slots in which the measured responses themselves separate a mechanism class, as annotated in the Drug Repurposing Hub[48], from all other test compounds, with a measured AUROC of at least 0.80; 15 of 20 slots were retained. Scored by how well each method’s predicted programme response ranked the compounds of the target class above the rest, Kairos had the highest mean AUROC of the nine methods compared (0.802), against 0.761 for STATE, the strongest published predictor, and 0.746 for LinearTime (Fig. 3e and Supplementary Fig. 2). Across nine predefined mechanism modules, each specifying a drug class, a target gene set and an expected direction of change, its mean AUROC of 0.683 was again the highest, against 0.646 for LinearTime and 0.582 for PRnet (Fig. 3g).

The predicted programme profiles also distinguished mechanism classes from one another. At the held-out 24 h, topoisomerase and HDAC inhibitors both repressed cell-cycle programmes in the forecasts, but HDAC inhibitors, whose non-histone targets include p53 and NF-*κ*B[49], raised the p53 and TNF*α*–NF-*κ*B programmes that topoisomerase inhibitors left unchanged or lowered, and topoisomerase inhibitors lowered the unfolded protein response; for most programmes with a substantial response, the predicted direction agreed with the measured one (Fig. 3f). The forecasts are trajectories, so they also assign each programme a half-change time, the hour at which it reaches half of its net change between 6 and 48 h, read from the integrated trajectory (Methods); discrete sampling does not measure this time directly (Fig. 3f and Supplementary Fig. 3b,d).

Two further tests asked whether the forecasts hold beyond the platform and time grid on which the model was fitted. Without retraining, forecasts made from L1000 transferred to sci-Plex3[7], a single-cell chemical screen profiled on a different platform, where their response correlation for 21 shared parent compounds was 0.178, against 0.054 for ExPO and 0.168 for LinearTime (Fig. 3h). Given the measured response at one time, the model anticipated the direction of the next transcriptional change with accuracy 0.818, against 0.747 for STATE and 0.803 for LinearTime (Fig. 3i).

### Single-cell populations are forecast at unmeasured times

Single-cell populations were forecast in two screens that test different parts of the model (Fig. 4a). Parse-Epi profiles 85 parent compounds in pooled A549 and THP-1 cells, resolved as A549-like and THP-1-like lineages, at 6, 24, 32 and 48 h; we withheld either 32 h, between measured times, or 48 h, beyond them. dyngen-KO provides nine regulatory systems simulated with dyngen[50] in three topologies, each with 100 transcription-factor knockouts that start from a shared unperturbed population, so it evaluates the genetic branch of the same model and comes with the regulatory network that generated the data. Mean responses were scored by ΔPCC and, because a response confined to some cells can vanish in the mean, predicted populations were also scored by the maximum mean discrepancy (MMD²)[51] to the measured cells in a 50-dimensional principal-component space. The comparison included the chemical predictors of the bulk benchmark, the genetic predictors CPA, PerturbNet and biolord[13, 17, 18], and the same simple baselines.

**Figure 4.**
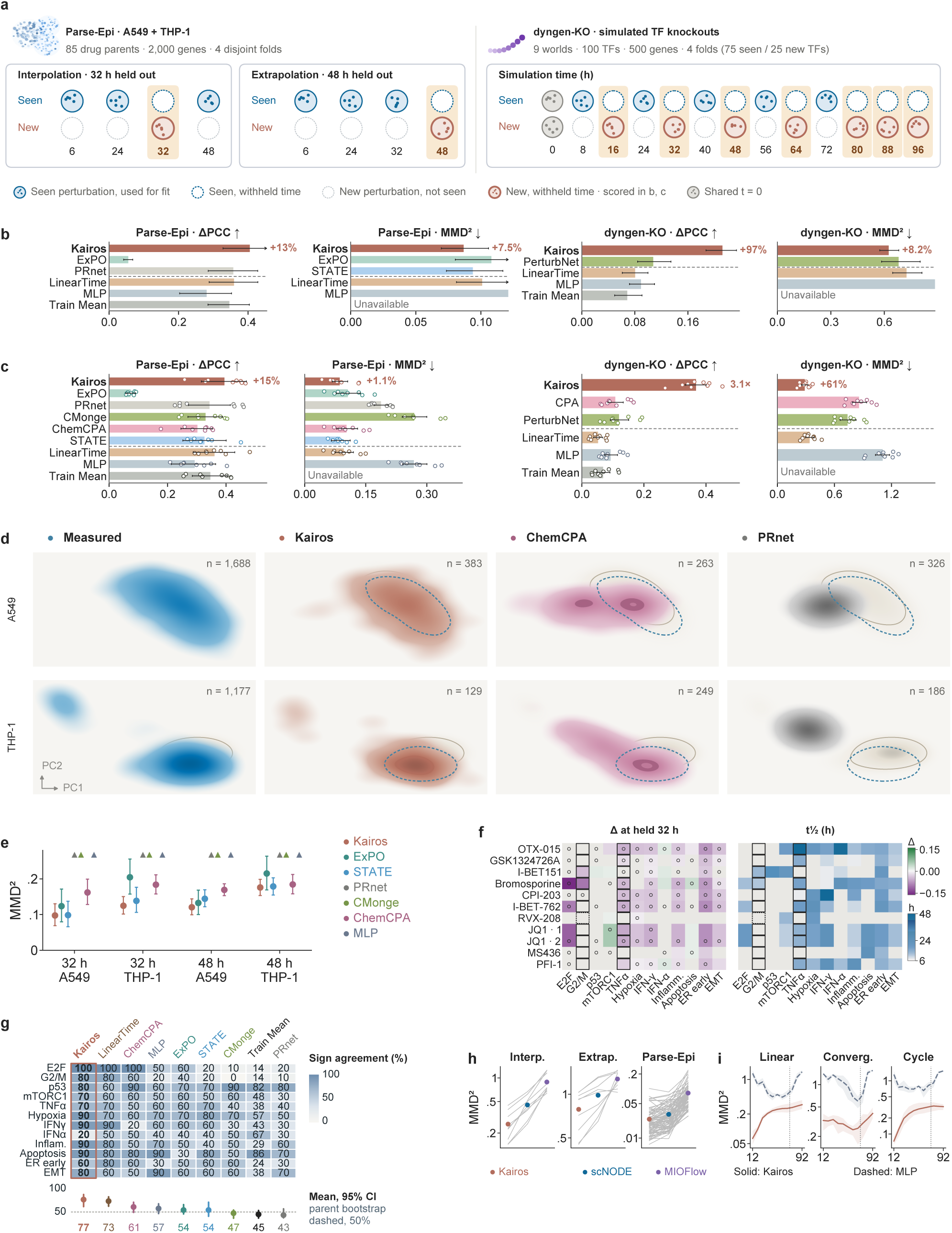
| **Kairos forecasts mean responses and cell-state distributions at unmeasured times. a**, Parse-Epi and dyngen-KO hold-outs for 85 parents and nine systems with 100 knockouts each. Parse-Epi withholds 32 or 48 h; dyngen-KO starts from a shared time- zero origin. **b**, Forward-looking mean-response ΔPCC and unbiased MMD² in 50 principal components, with predictors selected as in Fig. 3. Controls are projected where required; Train Mean has no population distance (Methods). Error bars show 95% bootstrap intervals. **c**, The response readout scores both endpoints for all methods. Points show strata. **d**, Within-lineage density plots show measured TC-H-106-treated cells and forecasts at 32 h. Grey shows measured controls; dashed blue contours mark 10% of peak measured treated density. Each method generates 512 cells. **e**, Within-lineage MMD² scores the forecasts. Bars show 95% parent-bootstrap intervals; triangles mark off-scale scores (Extended Data Fig. 5a). **f**, BET atlas of 32 h responses and half-change times for 11 drug entries and 12 programmes. Rings mark measured-sign agreement above the median amplitude; solid and dashed frames mark programmes whose predicted sign does or does not match the expected negative sign. Grey timing cells fall below the responsiveness threshold. **g**, Direction screening at 48 h scores sign agreement for each method’s ten parents with the largest absolute predicted programme responses. The bottom row gives equal-programme means and 95% intervals from 2,000 paired parent bootstraps that repeat the selection. The dashed line marks 50% (Extended Data Fig. 5c; Supplementary Note 4). **h**, Time hold-out forecasts in dyngen-KO and Parse-Epi are scored by forward-looking MMD². Symbols show means; grey lines connect individual systems or parents. **i**, Response-readout MMD² is shown at 11 dyngen-KO times unused in training. Solid and dashed lines show Kairos and MLP topology means; bands show ranges across three systems. The vertical line marks the last training time.

Kairos forecast single-cell responses most accurately in both screens, on the mean response and on the population distribution. Without a target-time control, its ΔPCC in Parse-Epi was 0.405, against 0.358 for PRnet, the strongest published predictor, and 0.360 for LinearTime, the strongest simple baseline, and its predicted populations had the lowest MMD², 0.087 against 0.094 for STATE and 0.101 for LinearTime (Fig. 4b and Extended Data Fig. 4a,c). In dyngen-KO the margin was widest, with a ΔPCC of 0.212 against 0.108 for PerturbNet and 0.089 for the MLP (Fig. 4b,c).

We also tested whether each forecast identified its own perturbation. Predictions and measurements were centred across the perturbations of each context[45], and a forecast counted as correct when the measured response of its own perturbation was the closest. Without a target-time control, in dyngen-KO, the forecast identified the correct knockout as its closest measurement for 72% of knockouts, against 7% for PerturbNet and 5% for the MLP. In Parse-Epi, where many compounds share responses, Kairos again ranked first (14%, against 11% for PRnet and 13% for the MLP; Extended Data Fig. 4e,f).

For the HDAC inhibitor TC-H-106 at the held-out 32 h, the measured treated cells of each lineage moved into a region that untreated cells do not occupy; Kairos’s predicted cells fell within that region, whereas ChemCPA’s and PRnet’s were displaced from it (Fig. 4d). Scored within each lineage by MMD², Kairos’s predicted lineage populations were the closest to the measured cells in all four lineage–time strata (Fig. 4e and Extended Data Fig. 5a).

At the level of transcriptional programmes, for BET inhibitors at 32 h, the predicted direction of programme change agreed with the measurement in 92% of responsive programme entries and 81% of all entries (Fig. 4f and Supplementary Fig. 4), and the standardized effects of five epigenetic drug classes correlated with the measured effects at 0.877 at 32 h and 0.647 at 48 h (Extended Data Fig. 5b). In a screening setting, in which each method selected for each programme the ten of 85 parent compounds with the strongest predicted response at 48 h, the predicted direction matched the measurement in 77% of Kairos’s selections, against 61% for ChemCPA and 73% for LinearTime (Fig. 4g); ranking by response magnitude is shown in Extended Data Fig. 5c.

Because the field is defined in continuous time, it can be read at any time, including later states of perturbations that were observed at earlier ones. Trajectory models such as scNODE[29] and MIOFlow[28] address this setting by fitting a separate model to each perturbation’s measured series. Trained once across all perturbations, Kairos described the later populations more accurately (MMD² 0.523 against 0.718 for scNODE and 1.08 for MIOFlow in dyngen-KO, and 0.0241 against 0.0303 and 0.0819 in Parse-Epi; Fig. 4h), and at 11 dyngen-KO times that were never used in training, including times beyond the last training time, its MMD² was 3.6–3.7 times lower than that of the MLP in each of the three topologies (Fig. 4i). The nonlinear gene-interaction field is responsible for much of this accuracy. Replacing it with a linear velocity model that keeps the same predicted controls (LinearField) raised the forward-looking MMD² of the double hold-out from 0.087 to 0.115 in Parse-Epi and from 0.624 to 0.743 in dyngen-KO, and the L1000 state error from 0.699 to 0.734, whereas the L1000 ΔPCC of the double hold-out did not improve (Supplementary Fig. 5c).

### Learned interactions link predicted dynamics to regulatory structure

Every forecast passes through the signed interaction matrix *W*, and *W* is learned from temporal expression data without any regulatory-edge labels. Its structure can therefore be tested against known regulation, and a predicted response can be traced to the interactions that carry it. dyngen-KO makes the first test exact, because the regulatory network that generated each simulated system is known. Ranked by magnitude, the entries of *W* learned on dyngen-KO recovered the true regulatory edges at 7.65 times the AUPRC expected at random, and the signs of *W* matched the activation or repression of the true edges with balanced accuracy 0.750 (Fig. 5a and Supplementary Fig. 6c). The interaction structure that produces the forecasts is thus aligned with the regulation that produced the data.

**Figure 5.**
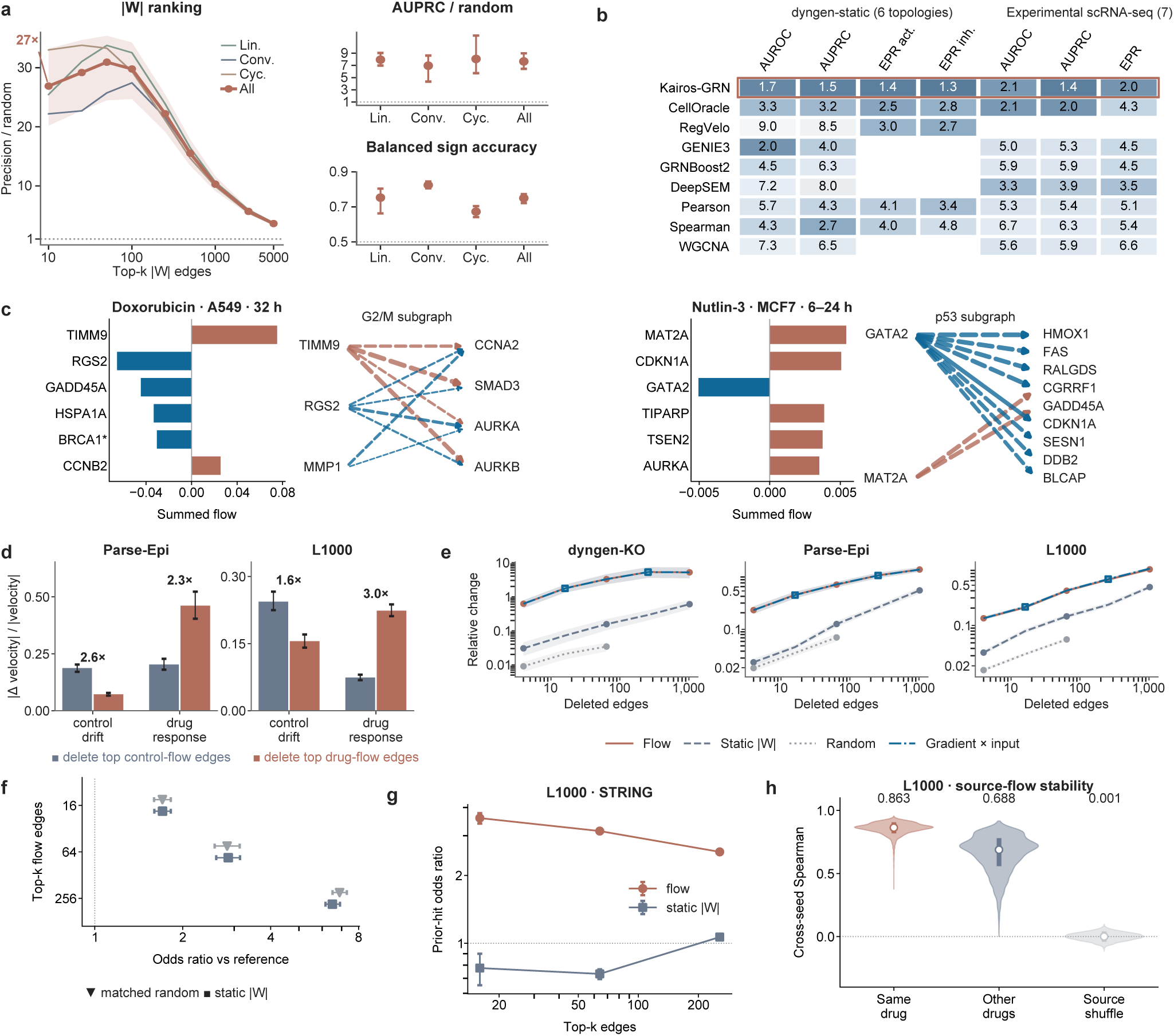
| **Learned interactions recover simulated regulation and explain forecasted changes. a**, The learned matrix *W* is scored against the generating dyngen-KO networks (*n* = 9 systems). Curves show top-*k* precision over random; thin lines denote topologies. Right panels show AUPRC over random and balanced sign accuracy; chance is dotted. **b**, Kairos-GRN, a separately trained static-inference variant, is evaluated on dyngen-static without priors and on the experimental GRN benchmark with CellOracle’s chromatin-accessibility base GRN as prior (Supplementary Table 5). Darker tiles mark better mean ranks (1 = best) across six topologies or seven datasets; blanks mark inapplicable metrics (Supplementary Fig. 7). **c**, Flow attributes G2/M changes to source genes for doxorubicin in A549 at 32 h; outgoing flow is integrated over 6–24 h for nutlin-3 in MCF7. Subgraphs show G2/M and p53 interactions. Red and blue show sign; width, magnitude. Solid edges and the star denote CollecTRI support; dashed, none. **d**, Velocity changes after deleting 16 edges in Parse-Epi and L1000, ranked by control flow (blue) or drug flow (red); labels give matched-to-mismatched deletion ratios. **e**, Curves show programme-velocity changes at fixed states after deleting *k* edges ranked by flow, gradient *×* input, static *|W |* or at random. **f**, Top flow edges after knockout are tested for enrichment along true directed paths within two steps of the knocked-out factor. Points compare flow with matched random edges and static weights. **g**, L1000 edges ranked by flow or static weight are tested for STRING physical-interaction enrichment (score *≥* 700). Points show odds ratios against degree- and expression-matched nulls (1,000 draws). **h**, Violins show cross-seed source-flow correlations of query *×* programme *×* seed-pair rows for the same compound, different compounds and shuffled sources; dots mark medians, bars interquartile ranges. Where shown, 95% intervals bootstrap systems or parents (Parse-Epi, *n* = 85; L1000, *n* = 269).

The same interaction backbone can also be used on its own for static network inference, the task most gene-regulatory-network methods address. We trained it separately as Kairos-GRN, a variant that reconstructs masked genes from static expression matrices without time integration or perturbation inputs and reads directed edge scores from its interaction matrix, separate from the dynamics field. Across 30 simulated networks in six topologies (dyngen-static), where Kairos-GRN also uses no prior and every gene is a candidate regulator, it had the best average rank among nine methods, including GENIE3, GRNBoost2, DeepSEM and CellOracle[35, 52–54] (Fig. 5b and Supplementary Fig. 7a). On seven experimental scRNA-seq datasets curated by BEELINE[55], where it used the same chromatin-accessibility base GRN as CellOracle as its prior, it again ranked first among eight methods, but all methods scored close to chance (Supplementary Fig. 7b).

To connect a predicted response to individual interactions, we defined interaction flow. At matched times, the predicted treated and untreated populations occupy different states and move at different velocities, and that difference is what makes the treated trajectory diverge from the control. It combines the perturbation’s shift of the field with the difference in background drift between the two states. Interaction flow distributes this difference, to first order, over the directed gene–gene edges of the fitted model, so that each edge receives the share of the response it carries (Methods); control flow distributes the untreated velocity over the edges in the same way. An attribution is useful only if it is faithful to the model it explains. Deleting the edges ranked highest by flow changed the predicted programme velocities far more than deleting the same number of edges ranked by static weight magnitude or chosen at random with matched degree and weight, in L1000, Parse-Epi and dyngen-KO alike (Fig. 5e).

The attribution also separates the control’s drift from the divergence of the treated trajectory. At every predicted state it produces the control’s own drift under the untreated field and, separately, the velocity difference that makes the treated trajectory diverge from the control (Fig. 2a). Control flow and perturbation flow ran through different interactions: deleting the 16 edges ranked highest by one velocity’s own flow changed that velocity 1.6–3.0 times more than deleting the 16 edges ranked by the other, in both L1000 and Parse-Epi (Fig. 5d). Control drift and the perturbation’s contribution are therefore carried by distinguishable parts of the learned network.

We then asked whether the attributions agree with evidence from outside the fitted model, at three levels. Against simulated ground truth, flow after a knockout followed the true regulatory paths: the 256 edges with the largest flow were enriched along directed paths of at most two steps from the knocked-out factor relative to matched random edges (odds ratio 6.9), and flow originating at the knocked-out factor accounted for 18.0% of the total, about 90 times its uniform expectation (Fig. 5f and Supplementary Fig. 6b). Against independent annotation in human cells, the 16 largest flow edges in L1000 were enriched for STRING physical interactions[56] (odds ratio 3.59). Because STRING links are undirected, this enrichment does not validate edge direction or sign; the 16 largest static weights were not enriched (odds ratio 0.78; Fig. 5g). Across independent fits, the source-flow profile of a compound was reproducible between random seeds (median Spearman correlation 0.86), more so than between different compounds (0.69; Fig. 5h and Supplementary Fig. 6a).

Applied to individual compounds, interaction flow shows which interactions the model uses for a given forecast. Doxorubicin, one of the held-out topoisomerase inhibitors whose G2/M repression the model forecast (Fig. 3d), illustrates the reading: at its predicted 32 h state in A549, the largest source of G2/M flow was positive (*TIMM9*), whereas the DNA-damage response genes *GADD45A* and *BRCA1*[57, 58] were among the sources contributing negative flow, in line with the G2/M repression that follows DNA damage (Fig. 5c). For nutlin-3 in MCF7, which activates p53 by antagonizing MDM2[38], the p53 target *CDKN1A* (p21) was among the two largest positive sources of p53-programme flow (Fig. 5c). Because the edges that produce a forecast are the edges that flow nominates, each forecast comes with a set of interactions that can be tested experimentally.

## Discussion

In transcriptomic screens, both untreated and treated cell populations evolve continuously over time. Across bulk and single-cell chemical screens, untreated controls drifted reproducibly between sampled time points, while perturbations drove compound-specific trajectories whose magnitudes exceeded background drift over the same intervals. These observations bear on how perturbation atlases are interpreted. Comparing treated profiles across exposure time points without a matched reference conflates perturbation progression with control drift, and a control sampled at one time point cannot substitute for a missing control at another. If drift depends on the transcriptional state cells occupy, as the diverging control programmes of the two lineages in the single-cell screen suggest, perturbed cells that enter new expression states also experience a different background drift from contemporaneous untreated controls, and even the standard matched-time difference then combines the perturbation-associated field shift with state-dependent differences in background motion. The noise-corrected drift energy, cross-project transfer and split-well repeatability analyses introduced here quantify these components in suitably replicated temporal atlases.

Formulating perturbation response prediction as conditional dynamics addresses this coupling directly. By defining a condition-specific vector field and evolving untreated cells under its zero-perturbation branch, Kairos turns the control reference into a model output while unifying chemical and genetic perturbations within a single operator. Recent benchmarks have found that deep perturbation predictors often fail to surpass simple baselines[44, 45], and here a time-aware linear baseline matched or exceeded the published predictors in several settings. Predictors that take the target-time control as input must rely on a projected control when none was measured, and such projections need not follow drift that depends on cell state, whereas models that map scalar exposure time directly to outputs are poorly constrained by the few time points a screen samples. Kairos instead learns a nonlinear vector field over expression space, in which many training perturbations visit diverse cellular states that jointly constrain one shared interaction operator. Across bulk, single-cell and simulated screens, integrating this field outperformed published predictors, simple baselines and a matched linear velocity field, with the widest margin when no target-time control was available. The learned dynamics also transferred from L1000[2] to the single-cell sci-Plex3 screen[7] without retraining.

Continuous-time trajectories also extend perturbation modelling from retrospective imputation to prospective experimental design. For withheld compounds and unsampled time points, Kairos recapitulated expected pathway-level dynamics, including the cell-cycle repression that follows DNA damage under topoisomerase inhibitors[37, 46], distinguished drug mechanisms of action and resolved lineage-specific population shifts. Because the learned vector field can be queried at any time point, inferred half-change times separate rapid from slower programme responses, indicating which exposure windows capture pathway engagement. Forward-looking forecasts without contemporaneous controls can also support virtual pre-screening of compound libraries, prioritizing molecules predicted to drive target transcriptional programmes.

Parameterizing the vector field through directed gene–gene interactions links trajectory forecasting to mechanistic attribution, and the attribution has to follow the trajectory rather than the static weights. In L1000, the largest static weights showed no enrichment for curated physical interactions[56]. Interaction flow, which evaluates how state- and perturbation-dependent messages traverse directed edges, was enriched for physical interactions, faithful under edge deletions, reproducible across fits and aligned with true regulatory paths in simulated knockouts[50]. It identifies the effective regulatory routes active along a trajectory and separates edges carrying background control drift from those driving the perturbation response. Each forecast thus nominates candidate genes for follow-up, such as *GADD45A* and *BRCA1* in the G2/M repression forecast for doxorubicin[57, 58] or *CDKN1A* along the nutlin-3–p53 axis[38], that can be validated by perturbing the nominated genes and profiling the resulting trajectories.

Following cellular trajectories from the moment of perturbation to fate commitment reaches beyond sparse post-treatment snapshots and deterministic flow. Because current chemical screens rarely profile a shared pre-perturbation origin alongside dense early time points, unseen compounds must be initialized from chemically related training profiles, leaving immediate-early transcriptional surges unobserved. Future atlases that pair a shared time-zero baseline for untreated and treated populations with denser temporal sampling will anchor integration directly at treatment onset. Along the trajectory itself, deterministic integration carries single-cell dispersion solely from variation in initial states. Extending conditioned vector fields to stochastic differential equations[30] or Schrödinger bridges[59] would capture intrinsic transcriptional noise and probabilistic fate bifurcations, including clonal symmetry breaking and rare drug-tolerant states[11]. More broadly, because the vector field is conditioned modularly on perturbation descriptors, extending static inputs to continuous doses, combinations and time-varying schedules opens a path from forecasting responses to modelling drug washout, sequential therapies and the rational control of cell states.

## Methods

### Forecasting perturbations without a concurrent reference

Let *T_p_*(*t*) and *C*(*t*) denote the treated cell population under perturbation *p* and the untreated control population observed at visible time points *t* ∈ 𝒯_vis_. Our goal is to forecast the transcriptional state of a query perturbation *p*^∗^ at a target time point *t*^∗^ where neither treated cells nor untreated controls may have been measured. For single-cell data, *T_p_*(*t*) and *C*(*t*) are empirical distributions of independently sampled expression vectors in R*^G^*; for bulk transcriptomic data, each condition mean is represented by a single expression vector. Because transcriptomic assays are destructive, individual cells cannot be tracked across time points. Writing *µ*[·] for the population mean, the same-time response is Δ*_p_*(*t*) = *µ*[*T_p_*(*t*)] − *µ*[*C*(*t*)], the quantity that conventional perturbation models predict. Between any two time points *t*_1_ and *t*_2_, the change in the treated population mean decomposes into control drift (first term) and response change (second term):

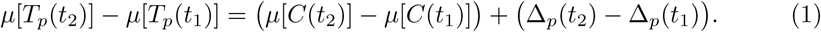

Equation (1) defines two distinct evaluation modes, which we term readouts. The **forward-looking readout** evaluates pre-experimental forecasting prior to any measurement at *t*^∗^: using only visible time points, the model must output the predicted absolute state distribution *T̂*_p∗_(*t*^∗^), which requires forecasting both terms on the right-hand side of equation (1). The **response readout** evaluates the net response contrast when the control *C*(*t*^∗^) has been measured at *t*^∗^: each predicted treated vector is anchored to the observed control via a shift of *µ*[*C*(*t*^∗^)] − *µ*[*Ĉ*(*t*^∗^)], requiring the model to forecast only the second term. In both readouts, held-out treated measurements are reserved for scoring; the measured target-time control *C*(*t*^∗^) enters prediction only in the response readout.

## Measuring control drift and response change in perturbation atlases

*L1000 control drift.* Analyses used LINCS L1000[2] Level 3 profiles of the 978 landmark genes in MCF7, A549 and VCaP. We retained experimental projects with at least two plates per time point, each with at least three passing DMSO control wells, and averaged control wells within plates. With *A*_12_ the mean squared distance between plates across two time points and *N*_1_*, N*_2_ the mean squared distances between plates within each time point, the noise-corrected control-drift energy is *H* = *A*_12_ − 1/2 (*N*_1_ + *N*_2_), which removes plate-to-plate technical variance and is zero in expectation when controls do not move. The transfer gain Γ is the reduction in noise-corrected squared error when a project’s 6→24 h control change is predicted by the mean change of all other projects rather than by no change. Both statistics were tested with 9,999 within-project permutations of whole-plate time labels (Fig. 1c). Control programmes were scored per plate as the mean landmark expression of each MSigDB Hallmark gene set[39] with at least 15 landmark members and 8% set coverage, minus the mean of all landmarks, and as PROGENy pathway activities[40] (univariate linear model on the 500-gene footprints); time-associated changes were tested with the same permutations and corrected by the Benjamini–Hochberg procedure[60] within each programme family (Fig. 1d).

*L1000 response change.* For drug responses (Δ*_p_*, treated minus same-plate DMSO), we removed each project’s common 6→24 h change and compared the cross-project correlation of the same compound’s response change with that of different compounds matched by plate layout, reagent multiplicity and well count (Fig. 1e). Splitting replicate wells into disjoint halves with change vectors 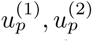 and cross-compound means 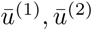 gives estimates of the shared and compound-specific change energies that are free of noise bias, because technical noise is independent between halves (Fig. 1f):

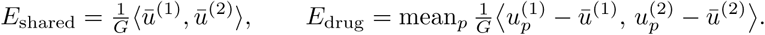

For display (Fig. 1b), a principal-component analysis was fitted separately for each cell line on centred, unscaled project means of controls and 12 compounds at 6 and 24 h; the 12 compounds were chosen by well count before expression was examined. Projected arrows are descriptive, and length comparisons use all 978 genes.

*Parse-Epi.* Cells were assigned to A549-like or THP-1-like lineages by two-cluster k-means on the first 50 principal components of all quality-controlled cells, with each cluster named by its enrichment for canonical epithelial or myeloid marker genes[61, 62] (Supplementary Note 4.3). Fig. 1 analyses used the 5,000 most variable genes after log(1 + CP10K) normalization; each response is the drug mean minus the same-time DMSO mean of the same lineage, and the combined view averages the two lineages. At each time, every drug entry was split across 24 second-round barcode wells, and the untreated condition comprised eight DMSO entries. Twenty random partitions split the wells into two 12-well halves and the DMSO entries into two four-entry halves. Correlations of response changes between halves measure repeatability (Fig. 1g); inner products between halves estimate drug-change and control-drift energies, and differences between halves at the same time estimate technical noise (Fig. 1h). Drug similarity is the cosine similarity of gene-centred 6→32 h response-change vectors in the combined view (Fig. 1i). For control programmes (Fig. 1j), each DMSO cell was scored as the mean expression of a Hallmark gene set (genes centred on all DMSO cells), summarized as the median per DMSO entry and lineage; the six programmes with the largest 6→48 h change in either lineage are shown. Formulae are collected in Supplementary Note 4.3.

## A perturbation-conditioned vector field with a zero-perturbation control branch

Kairos is built on two core assumptions. First, each perturbation reshapes the dynamical landscape governing cellular state motion into its own, so it modifies the vector field itself: *δf_p_*(*x*) = *f_θ_*(*x, p*) − *f_θ_*(*x,* 0) ≠ 0, which requires perturbation features to enter the vector field directly. Second, untreated and treated cells within an assay share one underlying regulatory system on which perturbations act, so the untreated control corresponds naturally to the zero-perturbation field *f_θ_*(*x,* 0) of the same conditioned model. Denoting by 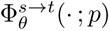 the flow map obtained by integrating *f_θ_*(·*, p*) from start time *s* to target time *t*, the state trajectories and predicted response are given by

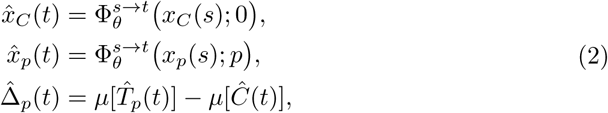

where gene expression is centred on the global mean of visible training controls and each state vector in a start population is integrated independently, preserving population dispersion from the initial state. Here, ‘landscape’ refers generally to the phase-space dynamics defined by the vector field: *f_θ_* is not restricted to be the gradient of a scalar potential, and the perturbation-induced field shift *δf_p_* is the primary object predicted and subsequently interpreted. The two-part velocity makes the model’s treatment of the control explicit. The velocity of a perturbed cell at state *x* is the time drift *f_θ_*(*x,* 0) it would have at that state without the perturbation plus the perturbation term *δf_p_*(*x*). Control drift is the untreated field evaluated where untreated cells are, and because drift depends on state and perturbed cells occupy states that untreated cells do not visit, the time drift of a perturbed population differs from the drift of its control. The measured same-time difference Δ*_p_*(*t*) therefore combines the perturbation term with the difference in time drift between the two states. The conditioned field evaluates both terms at the state each cell occupies. The control trajectory is obtained by integrating the zero-perturbation field from the control’s start state, so it is a model output. Below, we specify how *f_θ_* is parameterized through gene–gene interactions, how perturbation features enter the field, and how initial states are constructed for integration.

## Parameterizing the vector field via directed gene–gene interactions

A chemical or genetic perturbation acts on cellular components and propagates through gene–gene regulatory interactions, with individual genes exhibiting distinct response sensitivities. Drawing on graph-based perturbation architectures[16], each receiver gene *i* aggregates messages from all sender genes *j* through a shared signed, directed interaction matrix *W* ∈ ℝ*^G^*^×^*^G^* (indexed receiver *i* by sender *j*), and a nonlinear receiver *ρ_θ_* shared across all genes maps the aggregated cross-gene message and gene-level perturbation input to the gene’s instantaneous velocity:

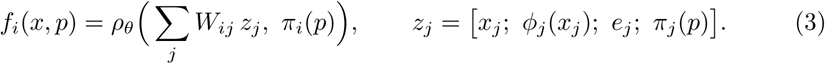

Each sender gene *j* contributes four components: its centred expression level *x_j_*; a gene-specific nonlinear encoding *ϕ_j_*(*x_j_*) learned with independent parameters per gene to accommodate heterogeneous expression-response curves; a gene-identity embedding *e_j_*, which identifies the source gene of each incoming message for the shared receiver; and its perturbation input *π_j_*(*p*). Following GEARS[16], the identity embeddings *e_j_* are smoothed over a gene co-expression graph constructed from visible training data, initializing co-expressed genes with proximate representations.

## Injecting chemical and genetic perturbations into the vector field

The perturbation input at gene *i* is defined as *π_i_*(*p*) = *M_i_*(*p*)*Bh_p_*, a learnable linear projection *B* of the perturbation descriptor *h_p_* gated by a binary mask *M_i_*(*p*); setting *p* = 0 yields *π_i_*(0) = 0 for the untreated control branch. A genetic knockout acts at its target gene only (*M_i_* = 1 for the knocked-out gene and 0 otherwise), so its perturbation signal propagates outward along the target gene’s column in *W* . For chemical compounds, the mask is active across all genes (*M_i_* = 1), and *h_p_* is the 256-dimensional UniPert embedding[63] of the parent compound: a radius-2, 2,048-bit Morgan fingerprint without chirality passed through the frozen affine 2,048→256 map of the pretrained UniPert compound encoder (repository revision 2f5d469, checkpoint unipert_model.pt), with no further activation or normalization. Every gene then transmits the shared projected compound vector *u_p_* = *Bh_p_*, and the routed perturbation component reaching gene *i* is (1 + ∑*_j_* *W_ij_*) *u_p_*—a single compound representation scaled by each gene’s incoming network weight. Gene-specific compound effects emerge within the nonlinear receiver *ρ_θ_*, where this scaled compound vector interacts with incoming identity and expression messages, and evolve further through subsequent time integration. Because most compounds lack comprehensive target annotations and annotated targets are rarely covered by the measured panels, the model represents a small molecule as acting globally on the cellular state.

## Constructing start states for unmeasured compounds

Integrating equation (2) requires an initial state at start time *s*. Measured perturbations are initialized directly from their latest visible observed state, and unmeasured transcription-factor knockouts in dyngen-KO[50] are initialized from the shared unperturbed wild-type population at *t* = 0. High-throughput chemical atlases, however, lack a shared time-zero origin: each compound is sampled only from its own early exposure time point, which is unavailable for an unmeasured compound. Kairos constructs an early start state at the latest visible time *s* (with *s* ≤ *t*^∗^) as a similarity-weighted average of measured responses from chemically related training compounds:

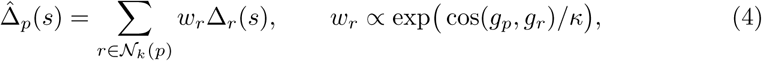

where *g* denotes the standardized UniPert descriptor, 𝒩*_k_*(*p*) comprises the *k* most similar training compounds by cosine similarity, and the weights *w_r_* sum to one. The initial treated state at time *s* is formed by adding Δ̂*_p_*(*s*) to the visible control at *s* (using the control from the query’s own series or project in L1000 where available; for single-cell data, cells from the donor training compounds are resampled according to *w_r_*, centred by subtracting their donor condition means, and recentred onto the retrieved start mean). Both the neighbour count *k* and temperature *κ* are selected via parent-grouped cross-validation within the visible fitting pool, excluding the query parent compound and all of its salt forms and aliases (Supplementary Note 1.3).

## Learning the vector field from unpaired temporal snapshots

Because destructive sampling precludes cell-to-cell tracking across time points and the training objective must apply uniformly to bulk and single-cell data, we train the vector field by minimizing the energy distance[42] between predicted and observed cell populations at the endpoints of visible time intervals. The energy distance requires no cell pairing and, for bulk data with one mean profile per condition, equals twice the scaled Euclidean distance *d* between predicted and observed profiles:

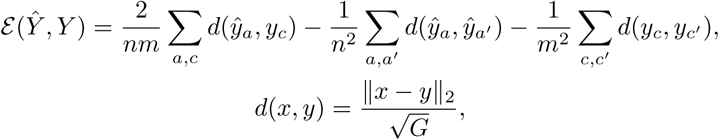

where *ŷ_a_* ∈ *Ŷ* and *y_c_* ∈ *Y* . At each training step, both branches of equation (2) are integrated over randomly sampled visible intervals, minimizing the sum of the interval-weighted treated-branch energy distance and the control-branch energy distance, together with light *L*_2_ regularization on off-diagonal entries of *W* and receiver output weights. Interval weighting prevents intervals with smaller overall transcriptional shifts from being dominated by large early changes. Apart from the co-expression graph used to smooth initial gene-identity embeddings, *W* receives no regulatory-edge labels, external pathway priors or sparsity constraints; all directed interaction structure in *W* is learned purely from temporal expression dynamics. Models are trained for a fixed budget of 900 updates using terminal weights. Architectural dimensions, hyper-parameters and scaling constants are listed in Supplementary Table 8, and symbols in Supplementary Table 7.

## Benchmark design

*Tasks and hold-outs.* Perturbations were partitioned into four disjoint folds grouped by parent compound (merging salts and synonyms) or target transcription factor. The withheld time was 24 h (interpolation) or 48 h (extrapolation) in L1000, 32 h (interpolation) or 48 h (extrapolation) in Parse-Epi, and several interpolation and extrapolation times in dyngen-KO; all treated and control observations at the held-out time points were excluded from training. Three tasks separate the two stages of prediction: the compound hold-out (unmeasured compound × measured time) evaluates start-state retrieval alone; the time hold-out (measured perturbation × unmeasured time), together with dyngen-KO knockouts started from the shared *t* = 0 origin, evaluates integration alone; and the double hold-out (unmeasured compound × unmeasured time) evaluates both. Stochastic fitted methods used three random seeds (0, 1 and 2). LinearTime used one deterministic ridge fit per fold and held-out time, with three seeded training-residual clouds centred on its predicted mean for single-cell population scores; Train Mean is deterministic.

*Comparators and the controls they receive.* Published perturbation predictors (PRnet[15], CMonge[20], ChemCPA[14], STATE[21] and ExPO[23] for compounds; CPA[13], PerturbNet[17] and biolord[18] for knockouts) were run with their officially recommended configurations; inputs and adaptations are listed in Supplementary Table 4. Simple baselines were an MLP adapted from PerturBench[43]; LinearTime, a ridge regression of the response on perturbation descriptors and time; and Train Mean, the equal-weighted mean of all visible training treated profiles[44, 45]. Under the forward-looking readout, Kairos generates its own target-time control, and every external method that requires a control input or outputs a differential response received a control projected linearly in physical time from the two nearest visible control means:

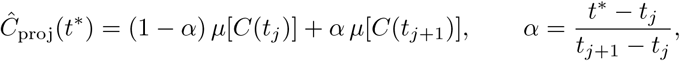

interpolating within the visible range and extrapolating from the last visible pair beyond it. Under the response readout, every method that accepts a control received the measured control at the query time (LinearTime includes it as an input feature in L1000); biolord takes no test-time control input and was evaluated under the forward-looking readout only, and Train Mean was scored relative to the measured control. Forward-looking panels in the main figures show, for each measure, ExPO and the strongest other published predictor under that readout; response-readout panels show all methods. All methods shared folds, held-out times and feature genes and one script scored every prediction.

*Trajectory models.* scNODE[29] and MIOFlow[28], which require a measured series for each perturbation, were fitted separately to each measured perturbation’s visible series and evaluated on the time hold-out task (Fig. 4h); Sagittarius[31] pooled visible series within each L1000 fold and held-out time; on the L1000 time hold-out its forward-looking ΔPCC was 0.080 and MSE 17.8, against 0.194 and 1.17 for Kairos.

*Model variants.* The neural variants each modify one component while holding folds, start states, scoring and the 900-update budget fixed: removing the gene-identity embeddings, replacing *W* with a shared dense multilayer perceptron of matched parameter count (∼ *G*^2^), or reducing the single-cell training sample from 32 to 8 particles per endpoint. LinearField is the linear-field version of Kairos: it keeps the retrieved or measured start state and the control prediction but replaces the gene-interaction field with a closed-form ridge regression (*α* = 1.0) of velocity on the start state and perturbation descriptor, extrapolated in a single step. Training budget (450 and 1,800 updates) and RK4 step density were varied in the same way (Supplementary Fig. 5).

## Evaluation metrics

*Response accuracy* (Figs. 3b,c and 4b,c). Predictions were scored against the measured response Δ*_p_*(*t*) = *µ*[*T_p_*(*t*)] − *µ*[*C*(*t*)]. Let *T̂_p_*(*t*) denote the integrated treated prediction, *T̃_p_*(*t*) the control-anchored treated prediction and *Ĉ*(*t*) the predicted control. The scored response is *µ*[*T̂_p_*(*t*)] − *µ*[*C*(*t*)] under the forward-looking readout and *µ*[*T̃_p_*(*t*)] − *µ*[*C*(*t*)] under the response readout, which equals Δ̂*_p_*(*t*) of equation (2). ΔPCC is the gene-wise Pearson correlation between predicted and measured responses for each perturbation and MSE the gene-wise mean squared error, both averaged across perturbations[44, 45]. Because the same observed control is subtracted from prediction and measurement, MSE equals the error of the predicted absolute state. Most of a response is concentrated in a subset of genes, so DEG ΔPCC and DEG MSE restrict scoring to each query’s differentially expressed genes. In the chemical screens these are the genes that pass a two-sided test against matched same-time DMSO at Benjamini–Hochberg *q <* 0.05, or the 50 genes with the largest measured |Δ| if fewer than five pass. In dyngen-KO they are the genes, among all 500, whose 64 measured cells differ from 64 same-time control cells by Welch’s *t*-test at *q <* 0.05, with no fallback; queries with fewer than two such genes are excluded.

*Perturbation identification* (Extended Data Fig. 4e,f). To test whether a forecast carries the response specific to its own perturbation, predicted and measured responses were first centred across the perturbations of each context[45], which removes the response they share. Centroid PCC accuracy is the fraction of pairwise comparisons in which a forecast correlates more with its own measured response than with that of another perturbation, and top-1 retrieval is the fraction of queries whose own measured response is the most correlated; ties count fractionally.

*Population distances* (Fig. 4). Single-cell populations were compared in a 50-dimensional principal-component space fitted on measured cells and used for scoring only. The distance is the unbiased maximum mean discrepancy[51] between the predicted cells 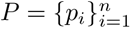 and the measured cells 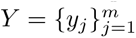,

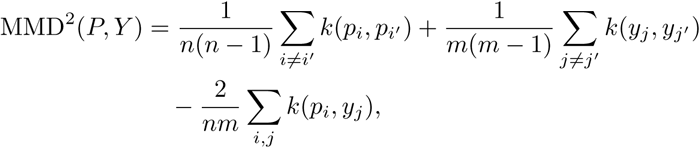

where 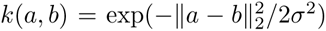 is the Gaussian kernel and the bandwidth *σ* is the median pairwise distance between measured cells. It compares sets of cells and is therefore undefined for Train Mean, which predicts a single point.

*Networks* (Fig. 5a,b). Edge recovery was scored over all non-self candidate edges by AUROC, AUPRC relative to random expectation, top-*k* precision relative to random, early precision ratio (EPR@100) and the balanced accuracy of activation versus repression signs. Definitions of all metrics are in Supplementary Table 9.

## Biological and temporal evaluations

These evaluations ask whether the benchmark forecasts recover the mechanisms, timing and lineage structure of the measured responses, and whether they hold up in screening and on another platform. They reuse the benchmark predictions without refitting. A programme response is the mean predicted response over the programme’s member genes.

*Mechanism of action* (Fig. 3d,e,g). The topoisomerase-inhibitor case examined all four test parent compounds annotated as topoisomerase inhibitors in the Drug Repurposing Hub[48] within the A549 48 h hold-out, scoring the Hallmark[39] G2/ M checkpoint, E2F targets and MYC targets V1 programmes from the response-readout forecasts of the double hold-out. To test mechanism discrimination across the library, nine mechanism modules, each specifying a drug class, a target gene set and an expected direction of change, were defined from the Drug Repurposing Hub, MSigDB Hallmark, PROGENy[40] and the literature cited in Supplementary Table 6. Each test parent compound was scored by its signed mean predicted response over the module genes, and AUROC measured how well this score separated compounds of the target class from all other test compounds (Fig. 3g). The scorecard (Fig. 3e) applied the same score to six mechanism–programme pairs, including sorafenib → ATF4 targets outside the nine modules, in cell lines with enough test compounds per class. Of the resulting 20 cell line × held-out time slots, the 15 in which the measured responses themselves separated the class (AUROC ≥ 0.80) were retained, so that methods were compared where the measurements carry a clear mechanism signal.

*Response timing and unsampled times* (Figs. 3f,i and 4f,h,i). Screens measure a response at a few times, and the field supplies its course between and beyond them. Hourly programme trajectories over 6–48 h were obtained by integrating the field from the nearest visible start state at or before each hour, as for forecasts at visible query times, without correction towards later observations. For a programme curve *y*(*t*) with net change *D* = *y*(48) − *y*(6), the half-change time is the earliest hour at which sign(*D*)[*y*(*t*) − *y*(6)] ≥ |*D*|/2; it is reported for programmes whose predicted response reaches a median threshold defined for each dataset. Next-step direction accuracy (Fig. 3i) tests local progression: given the measured response at one time, it is the sign agreement between the predicted and measured change to the next time, over the 50 genes with the largest measured change. For populations, the time hold-out compared predicted and measured cells at the held-out times by MMD² (Fig. 4h), and in dyngen-KO models were also queried at 11 intermediate times {12, 20*, . . . ,* 92} never used in training, including times beyond the last training time (Fig. 4i).

*Responses within lineages* (Fig. 4d,e). Parse-Epi mixes two lineages, so a population forecast can match the pooled cells while placing the response in the wrong lineage. Cells were labelled A549-like or THP-1-like by a two-component Gaussian mixture fitted to the epithelial-minus-myeloid marker scores of visible DMSO cells, and MMD² was computed within each lineage in a lineage-specific principal-component space, with 95% parent-bootstrap intervals.

*Compound prioritization* (Fig. 4g). To mimic a screen that follows up only the compounds a model ranks highest, each method ranked all 85 Parse-Epi parent compounds under the forward-looking readout by the magnitude of its predicted programme response at the held-out 48 h. For each of 12 Hallmark programmes, direction accuracy is the sign agreement between predicted and measured responses among the method’s top ten, with fractional membership at ranking ties, and programmes are weighted equally (Supplementary Note 4.2).

*Transfer across platforms* (Fig. 3h). This test asks whether forecasts hold on a platform not used for fitting. Models fitted on L1000 predicted 24 h, 10 µM sci-Plex3[7] pseudobulk responses on the shared landmark genes without retraining, scored by ΔPCC over 21 shared parent compounds.

## Learned interactions

*Interaction flow.* The instantaneous velocity difference between the treated and control branches at matched times, *f_θ_*(*x^T^ , p*) − *f_θ_*(*x^C^,* 0), is the rate at which the predicted response evolves. It comprises the direct perturbation-induced field shift *δf_p_*(*x^T^* ) and the state-divergence contribution *f_θ_*(*x^T^ ,* 0) − *f_θ_*(*x^C^,* 0), and interaction flow attributes their sum to directed edges to first order. With *z_j_* the 25-dimensional sender message in equation (3) and ∇*ρ_i_* the gradient of receiver gene *i*’s decoder at the midpoint between the treated and control aggregated messages, the perturbation flow along edge *j* → *i* (*j* ≠ *i*) is

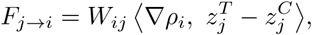

and control flow attributes the untreated velocity relative to the centred reference state in the same way, so that both terms of equation (1) can be traced to directed edges. Self-loop terms, direct local perturbation inputs and higher-order residuals are defined in Supplementary Note 2.1. For a chemical perturbation, the perturbation-feature channel of *z_j_^T^* − *z_j_^C^* is identical across senders, so its contribution to incoming flow at gene *i* is proportional to *W_ij_*, whereas the expression-driven channels vary across senders. Because *∂f_i_/∂x_j_* equals *W_ij_* times a state-dependent factor that can change sign, sign recovery was evaluated empirically against simulated networks. For Fig. 5c, doxorubicin flow was evaluated at the predicted 32 h state in A549 and summed over G2/M checkpoint receiver genes, and nutlin-3[38] flow in MCF7 was integrated over log time from 6 to 24 h.

*Evaluation of learned interactions* (Fig. 5a,d–h). (1) Faithfulness: in fitted models, the top *k* non-self edges ranked by |*F*|, by gradient × input, by static weight |*W*| or by receiver-degree- and |*W*|-decile-matched random selection were set to zero, and the relative change in programme velocities at fixed states was recorded; channel selectivity (Fig. 5d) deletes the 16 edges ranked highest by control or perturbation flow and measures the change in each velocity. (2) Ground truth: in dyngen-KO, off-diagonal entries of *W* were scored against the generating network, and the top flow edges after a knockout were tested for enrichment on true directed paths of at most two steps from the knocked-out factor. (3) External annotation: in L1000, top flow edges were tested for enrichment in human STRING v12.0 physical interactions[56] (taxon 9606, combined score ≥ 700; STRING identifiers mapped to preferred gene symbols, and L1000 Entrez identifiers to symbols, giving 86,519 undirected pairs) against nulls matched on sender out-degree, receiver in-degree and visible-training expression. (4) Reproducibility: source-gene flow profiles were correlated across independently trained seeds.

*Kairos-GRN.* For benchmarks that provide only static expression matrices, we trained a separate variant that reuses Kairos’s directed message-routing backbone in a self-supervised masked-gene reconstruction task, without time integration or perturbation inputs, and exports directed edge scores from its interaction matrix; on the experimental GRN benchmark, STRING protein–protein interactions route non-TF expression through interacting TFs without contributing candidate edges. It was compared with the static-network methods of Supplementary Table 5 (Supplementary Note 2.4).

## Datasets

**LINCS L1000**[2] (GEO GSE92742 and GSE70138): Level 3 normalized gene-expression profiles, averaged by condition across 978 landmark genes at 10 µM and 6, 24 and 48 h in MCF7 (10,656 conditions) and A549 (4,431 conditions), requiring at least three passing treated wells and three same-plate DMSO control wells per condition. The double-hold-out test set comprises 269 parent compounds with complete temporal series; Fig. 1 additionally includes VCaP. **Parse-Epi**: the Parse Biosciences epigenetic drug time course, a two-lineage single-cell screen of 88 epigenetic drug entries (85 parent compounds) in pooled A549 and THP-1 cells at 2.5 µM across 6, 24, 32 and 48 h (928,336 quality-controlled cells); UMI counts were normalized to log(1 + CP10K), and 2,000 highly variable genes (HVGs) were selected on visible training cells within each fold × held-out time. **sci-Plex3**[7] (GEO GSE139944, the sci-Plex3 experiment): 24 h, 10 µM single-cell pseudobulk responses across shared L1000 landmark genes (21 shared test parent compounds). **dyngen-KO**[50]: nine simulated gene-regulatory systems spanning linear, bifurcating–converging and cyclic topologies (500 genes including 100 transcription factors per system), profiling wild-type and 100 transcription-factor knockouts across coarse time points *t* ∈ {0, 8*, . . . ,* 96} (64 cells per condition) and 11 test-only dense intermediate times {12, 20*, . . . ,* 92}. **dyngen-static**[50]: a static network-inference benchmark of 30 independent simulated networks across six topologies. **Experimental GRN benchmark**: seven experimental scRNA-seq datasets curated by BEELINE[55], named by cell type or differentiation lineage (hESC, hHep, mDC, mESC, mHSC-E, mHSC-GM and mHSC-L) and paired with reference regulatory networks. Full preprocessing details are provided in Supplementary Note 3 and Supplementary Tables 2 and 3.

## Statistics and reproducibility

Independent units are parent compounds (L1000, *n* = 269 in the double hold-out and 2,931 in the time hold-out task; Parse-Epi, *n* = 85; sci-Plex3, *n* = 21), simulated systems (dyngen-KO, *n* = 9), static networks (dyngen-static, *n* = 30), experimental scRNA-seq datasets (*n* = 7) and experimental projects (Fig. 1). Confidence intervals are percentile intervals from 2,000 paired bootstrap resamples of independent units. Tests are two-sided: within-project permutations (Fig. 1), exact sign flips across dyngen-KO systems and Wilcoxon signed-rank tests across compounds, with Benjamini–Hochberg correction within each panel’s family of tests. In box plots, boxes span the interquartile range, centre lines mark medians and whiskers extend to 1.5 times the interquartile range.

## Data availability

The dyngen-KO simulation data, dyngen-static expression data and processed experimental GRN benchmark datasets, together with their reference networks, are publicly available at Zenodo (https://doi.org/10.5281/zenodo.24551371)[64] under CC BY-NC 4.0. LINCS L1000 data are available through the LINCS L1000 project website (https://clue.io/data/CMap2020); we used Level 3 normalized gene-expression profiles restricted to the 978 landmark genes. Raw sci-Plex3 data are available from GEO (GSE139944). Parse-Epi data were obtained from Parse Biosciences (High-Throughput Single Cell Profiling of a Drug Screen with Evercode WT Mega 384). The seven experimental scRNA-seq datasets were obtained from the BEELINE v3 data repository (https://doi.org/10.5281/zenodo.3701939)[65].

## Code availability

The Kairos implementation, training and evaluation code, usage examples and main-figure source data are maintained in the GitHub repository (https://github.com/ykongxiang/PerturbationDynamics). An interactive companion website, which shows the conditioned landscapes and the forecasts for selected cases, is available at https://ykongxiang.github.io/KairosWeb/.

## Acknowledgements

This work was supported by the National Science and Technology Innovation – Major Program (No. 2022ZD0115101), the National Science and Technology Major Project of China (No. 2021YFA1301603), the SOE Dean Special Project Fund (SOE-DSPF) Program of Westlake University (Project No. WU2025B006), and the Center of Synthetic Biology and Integrated Bioengineering of Westlake University (Project No. WU2024A004).

## Author contributions

Y.Y. and Z.Z. developed the methodology. Y.Y. conducted the research, analysed the results and drafted the manuscript, which was reviewed and revised by Y.Y., Q.Y., Y.G., X.C., Y.L. and Z.Z. Q.Y., Y.G., Y.L., X.Z., L.Z., K.Y. and Y.Z. contributed to research discussions. Q.Y., Y.G., X.Z. and S.Z.L. coordinated the project. Z.Z. and S.Z.L. provided research support and resources, with funding from S.Z.L.

## Extended Data

**Extended Data Fig. 1.**
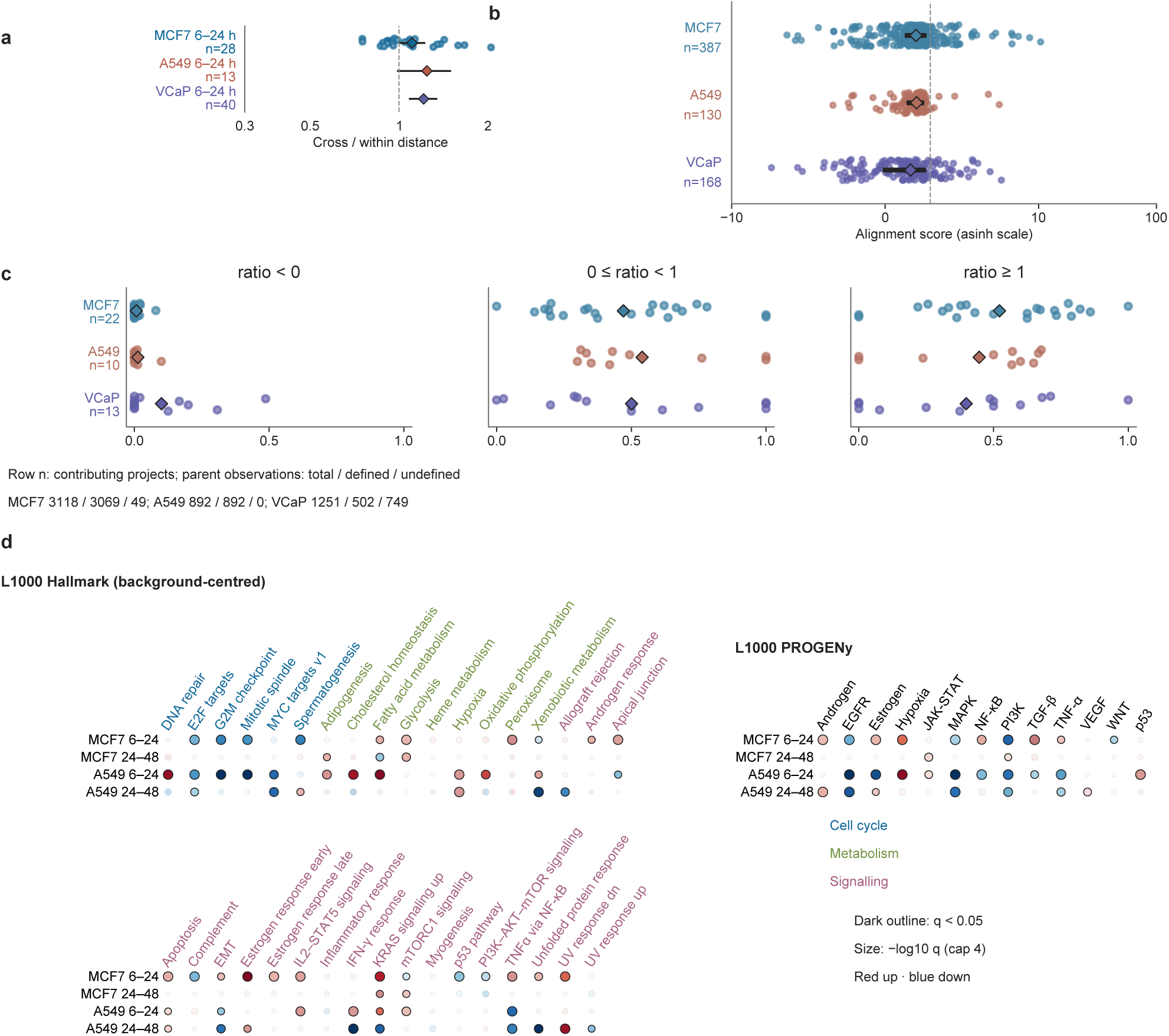
Untreated controls drift across exposure intervals in the bulk screen. **a**, LINCS L1000 control distances across 6–24 h are scaled by within-time distances. Points represent projects. Diamonds show means and error bars show 95% project-bootstrap intervals. **b**, Cross-fitted response alignment is shown for 6–24 h. Diamonds and bars indicate medians and interquartile ranges on an inverse hyperbolic sine scale; the dashed line marks 1. **c**, Response progression over 6–24 h is expressed relative to control drift. Columns show fractions of defined ratios below zero, in [0, 1) or at *≥* 1. Points show contributing projects (MCF7, *n* = 22; A549, *n* = 10; VCaP, *n* = 13). Diamonds show pooled fractions. **d**, Hallmark and PROGENy control-programme changes, with programmes in columns, are shown in MCF7 and A549 over 6–24 and 24–48 h. Red and blue indicate increases and decreases; size shows *−* log_10_ *q*, capped at 4, and outlines mark Benjamini–Hochberg *q <* 0.05 (Methods).

**Extended Data Fig. 2.**
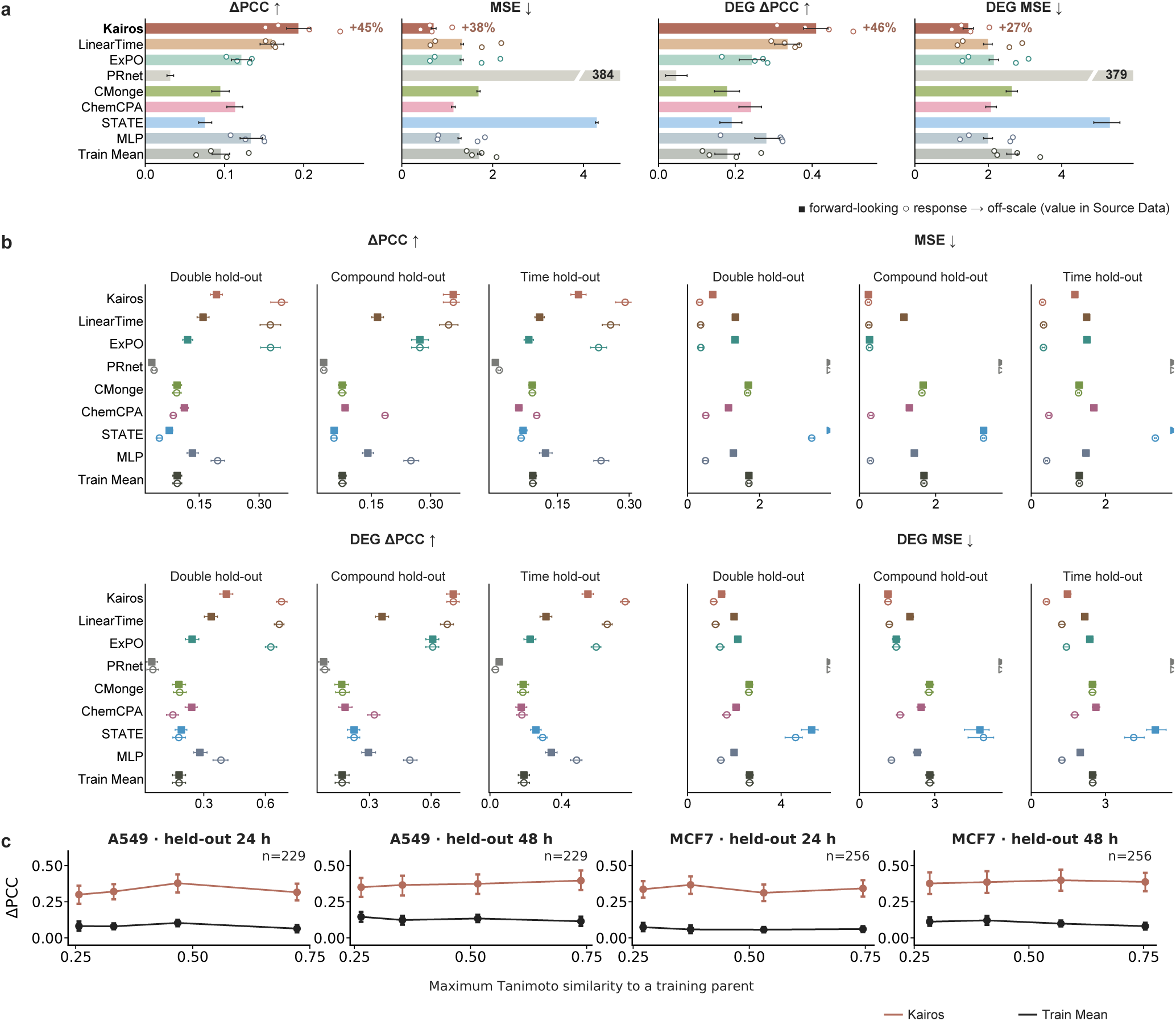
Kairos leads bulk response prediction across hold-out tasks. **a**, The LINCS L1000 double hold-out is scored under the forward-looking readout for all methods that provide it (*n* = 269 parent compounds). Bars show mean ΔPCC and MSE for all genes and for differentially expressed genes, with 95% bootstrap intervals. Each point represents one of four cell line–time strata. Arrowheads mark values beyond the axes. Red labels give the lead of Kairos over the best method other than LinearTime. **b**, The same metrics are shown across the double hold-out, compound hold-out and time hold-out. Filled squares mark the forward-looking readout and open circles the response readout, with 95% bootstrap intervals. The time hold-out includes *n* = 2,931 measured parent compounds (Methods). **c**, ΔPCC for Kairos and Train Mean is shown within four bins of maximum Tanimoto similarity to a training parent compound. Red marks Kairos, and separate panels show the cell line–time strata.

**Extended Data Fig. 3.**
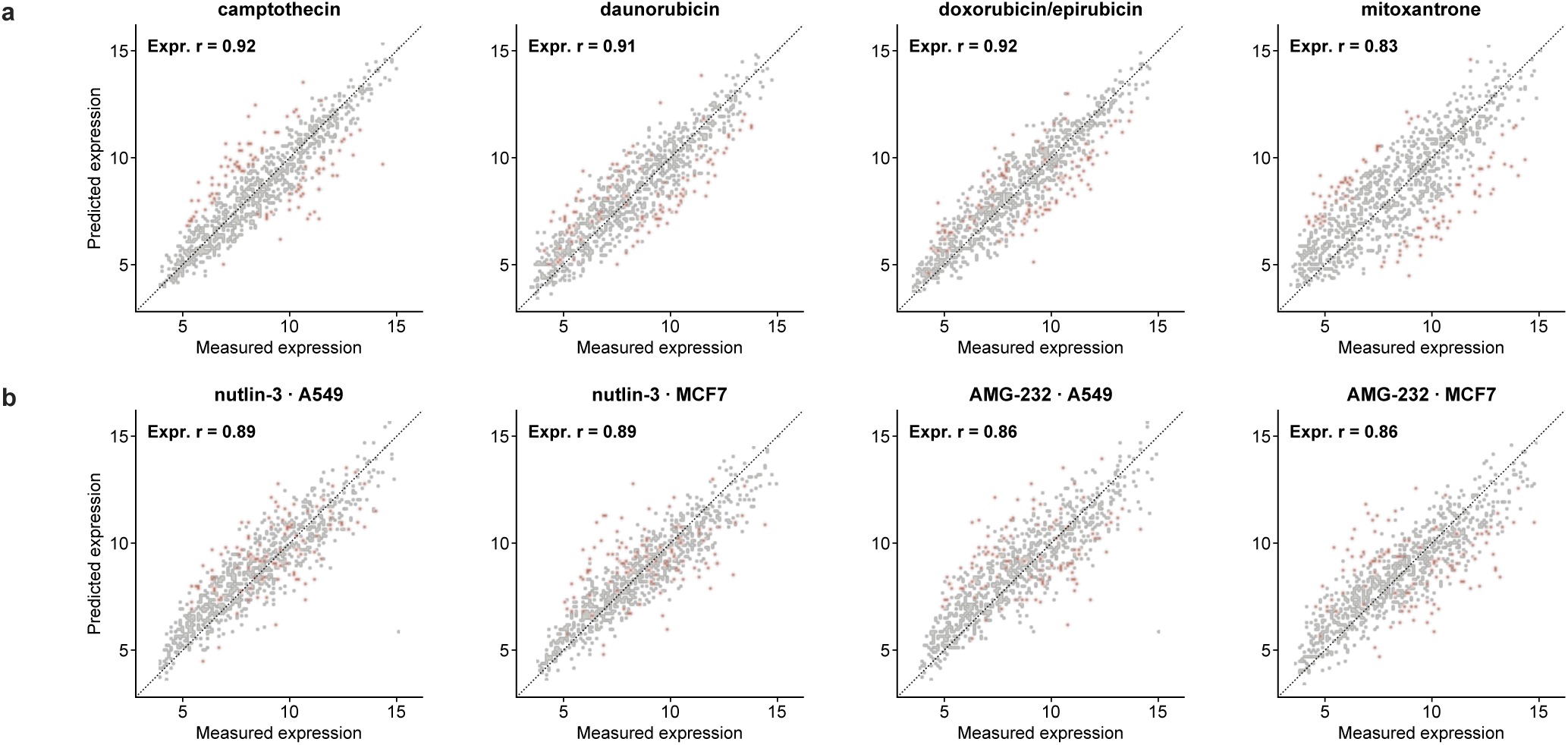
Bulk forecasts recover transcriptional profiles for topoisomerase and MDM2 inhibitors. **a**, Measured and forecast expression of the 978 landmark genes at 48 h are plotted for each A549 topoisomerase inhibitor parent compound under the response readout. Red marks the 100 genes with the largest measured response; Expr. *r* is the Pearson correlation of absolute expression across all 978 genes. **b**, Forward-looking forecasts of expression at 48 h are shown for nutlin-3 and AMG-232 in A549 and MCF7, with the same marking and correlation.

**Extended Data Fig. 4.**
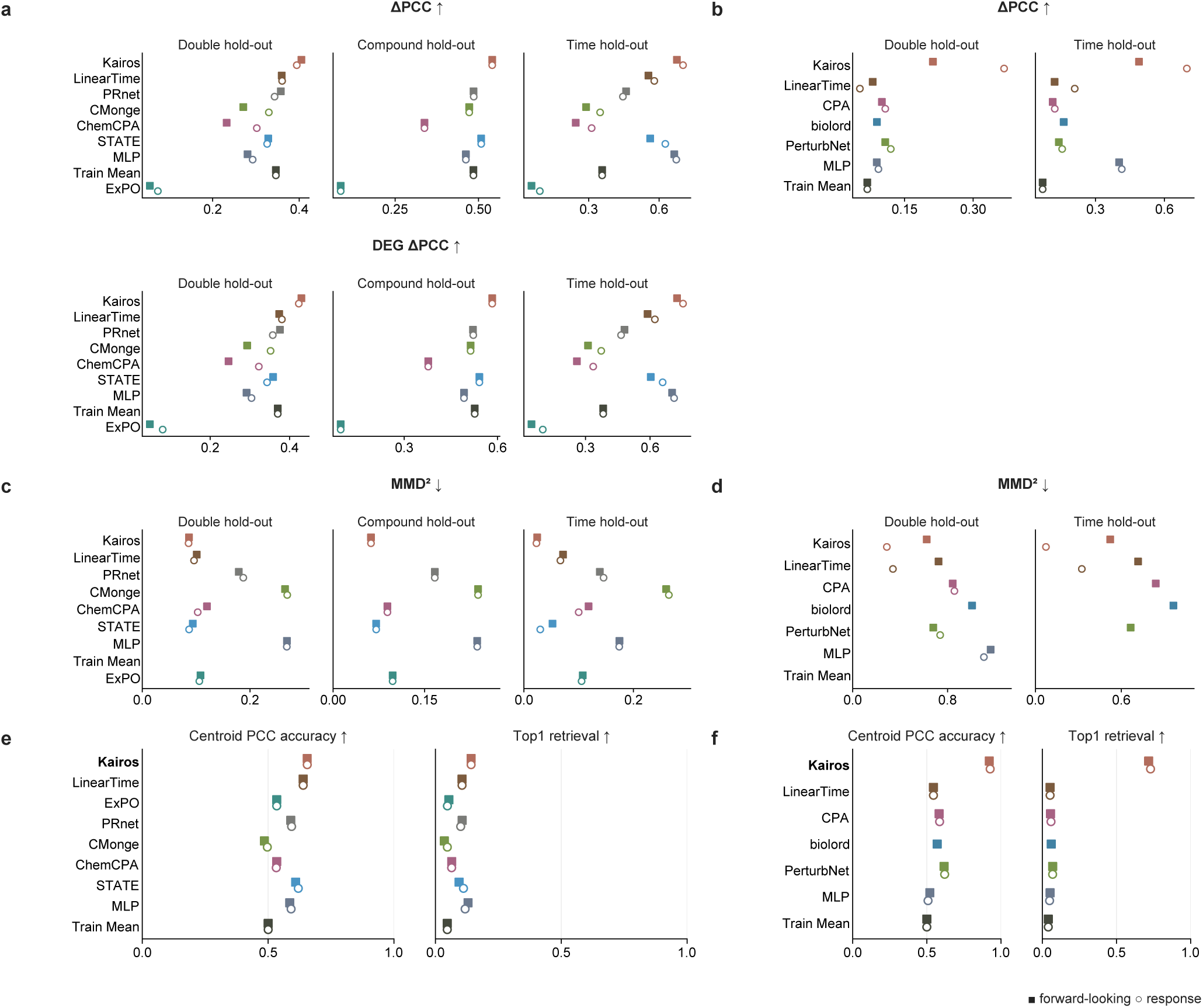
Kairos leads single-cell benchmarks for response, population distance and perturbation identification. **a**, Parse-Epi mean responses are scored across the double, compound and time hold-outs (*n* = 85 parent compounds). The upper and lower panels show ΔPCC and DEG ΔPCC. Filled squares denote the forward-looking readout and open circles the response readout throughout; arrowheads mark off-scale scores. **b**, dyngen-KO mean responses are scored by ΔPCC for the double and time hold-outs. Each score summarizes *n* = 9 systems. **c**, Parse-Epi population distances are scored across the same tasks as in a. Smaller unbiased MMD² indicates closer populations (Methods). **d**, dyngen-KO population distances are scored by MMD² for the tasks in b. Train Mean has no population distance; missing method–task combinations have no mark. **e**, The Parse-Epi double hold-out tests compound identification. Centroid PCC accuracy scores pairwise discrimination; top-1 retrieval scores whether a query’s own measured response ranks first (Supplementary Table 9). **f**, The dyngen-KO double hold-out tests knockout identification using the same metrics. biolord contributes only a forward-looking score.

**Extended Data Fig. 5.**
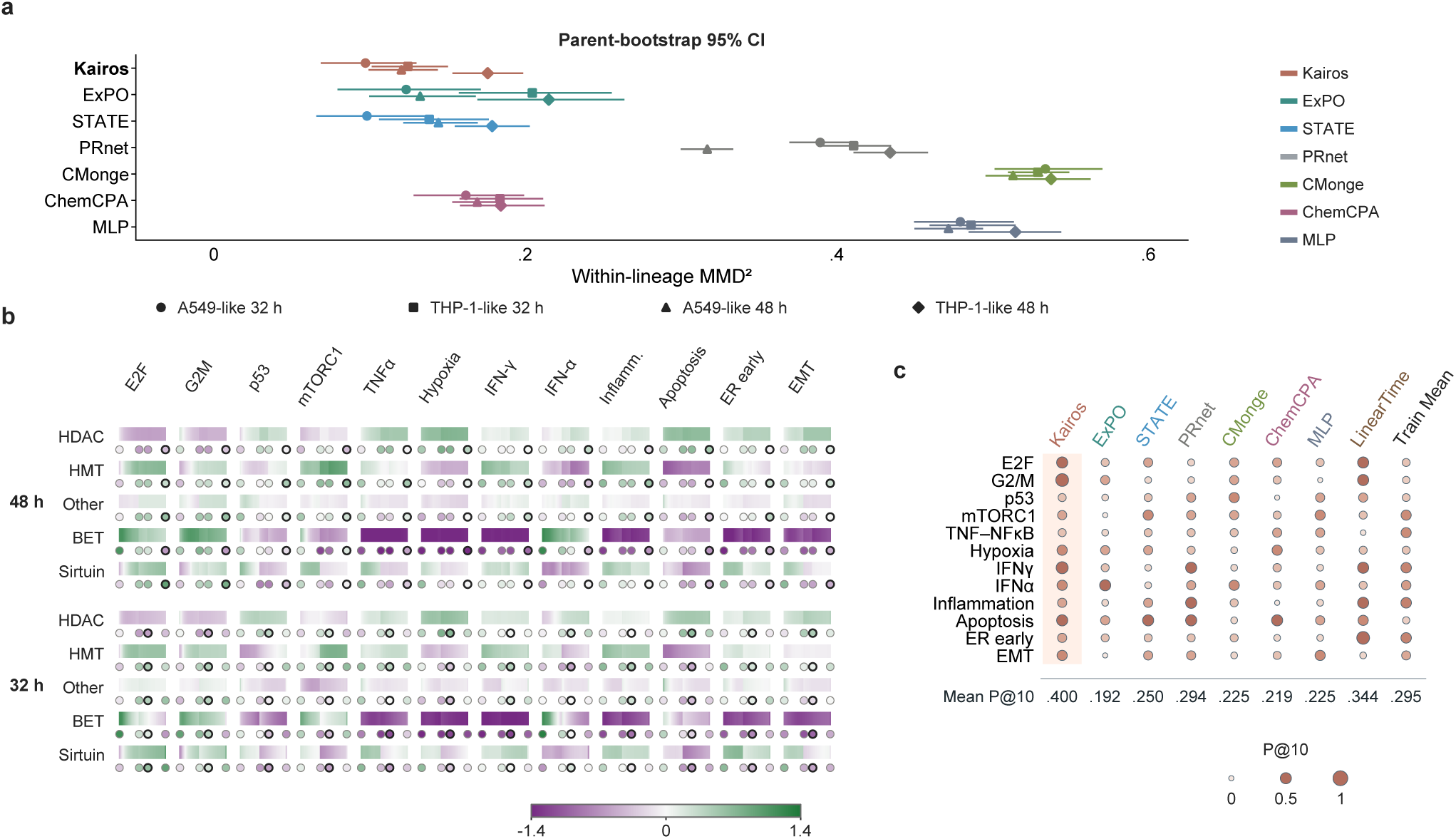
Forward-looking forecasts resolve lineage populations and epigenetic programme responses. **a**, Within-lineage MMD² of all methods in the Parse-Epi double hold-out at 32 and 48 h, as in Fig. 4e. Symbols distinguish lineage–time strata. Scores are seed medians, averaged over parents and then equally over folds. Bars show 95% parent-bootstrap intervals (*n* = 80– 84 for MLP; *n* = 85 otherwise). **b**, Standardized effect trajectories are shown for five epigenetic classes with at least four entries and 12 Hallmark programmes. Strips show hourly predictions over 6–48 h; dots show measured class effects and rings mark the withheld 48 h or 32 h measurement. **c**, Magnitude Precision@10 at 48 h measures how often each method’s ten highest-ranked parents fall in the measured upper quartile of absolute programme responses (*n* = 85; Supplementary Note 4). Dot size and colour encode precision; ties contribute fractional counts. The bottom row reports the mean across the 12 programmes. Fig. 4g scores direction for the same selections.

