## Supplementary_Info for "Learning cellular perturbation responses as conditional dynamics"

*Corresponding author(s). E-mail(s): zlzang@tias.ac.cn; stan.zq.li@westlake.edu.cn;


#### Supplementary Information

This Supplementary Information contains the Supplementary Tables, the Supplementary Notes and the Supplementary Figures with their legends. The Notes give the definitions and derivations that the main text and Methods refer to: the model and its training (Note 1), interaction flow and the static-network extension (Note 2), the benchmark protocol (Note 3) and scoring (Note 4). Settings, data, comparator configurations and metric definitions are given as Supplementary Tables. Plotted values are supplied with the corresponding figure Source Data.

#### Contents


**Supplementary Tables**

- Supplementary Table 1 | Measured temporal structure (supplied separately)

- Supplementary Table 2 | Datasets, data scale and independent scoring units
- Supplementary Table 3 | Visible times and test-time queries by task
- Supplementary Table 4 | Perturbation-prediction comparators
- Supplementary Table 5 | Static-network inference comparators
- Supplementary Table 6 | Mechanism modules, gene sets and expected directions
- Supplementary Table 7 | Notation
- Supplementary Table 8 | Settings and compute
- Supplementary Table 9 | Additional metrics

**Supplementary Notes**

- Supplementary Note 1 | Model definition and training
- Supplementary Note 2 | Interaction flow and the evaluation of learned interactions
- Supplementary Note 3 | Benchmark protocol
- Supplementary Note 4 | Metrics, modules and statistics

**Supplementary Figures 1–7** follow, each with its legend; Extended Data Figs. 1–5 accompany the main text.

### Supplementary Table 1 | Measured temporal structure

Supplied separately as a workbook with eight sheets, one for each kind of content: L1000 control drift and transfer, L1000 programme change, Parse-Epi drug and DMSO programme change, repeatability and identity retrieval, energies, lineage composition and response similarity. The quantities are defined in Supplementary Note 4.3.

### Supplementary Table 2 | Datasets, data scale and independent scoring units

| Dataset and source | Data scale and gene space | Independent scoring units |
| --- | --- | --- |
| L1000 [1]; GEO GSE92742, GSE70138 | MCF7: 10,656 conditions (4,879 parents); A549: 4,431 conditions (2,612 parents); Fig. 1 adds VCaP (292 DMSO plates); 978 landmark genes | $n = 269$ test parents (MCF7: 256; A549: 229) |
| Parse-Epi; Parse Biosciences epigenetic drug time course (parsebiosciences.com) | 928,336 cells, 356 conditions (88 epigenetic drugs; A549 + THP-1 pool); 2,000 HVGs per fold × hold-out (5,000 in Fig. 1) | $n = 85$ parent compounds |
| sci-Plex3 [2]; GEO GSE139944 | 29 matched drug×cell line pseudobulk conditions (A549, MCF7); Shared L1000 landmarks | $n = 21$ shared parents |
| dyngen-KO [3]; Simulated (3 topologies×3 systems) | 84,032 states, 1,313 conditions per system (100 knockouts + wild type, 64 cells; 900 knockouts total); 500 genes (100 TFs) | $n = 9$ systems |

| Dataset and source | Data scale and gene space | Independent scoring units |
| --- | --- | --- |
| dyngen-static [3]; Simulated (6 topologies×5 networks) | 2,000 cells per network (1,600 train / 400 val); 100 genes (9,900 edges) | $n = 30$ networks |
| Experimental GRN benchmark, curated by BEELINE [4]; Zenodo `10.5281/zenodo.3701939` | 7 datasets (hESC, hHep, mDC, mESC, mHSC-E, mHSC-GM, mHSC-L; 383–1,071 cells); TFs ∪ top 500 HVGs (560–1,120 genes) | $n = 7$ datasets |

### Supplementary Table 3 | Visible times and test-time queries by task

| Task / dataset | Visible times | Test-time queries |
| --- | --- | --- |
| L1000 | 6 and 48 h, or 6 and 24 h | 24 h or 48 h; 10 µM |
| Parse-Epi | 6 and 24 h, plus the other non-held-out time | 32 h or 48 h; 2.5 µM |
| dyngen-KO | 8, 24, 40, 56, 72 | 16, 32, 48, 64 (interpolation); 80, 88, 96 (extrapolation); dense evaluation at 11 times $\{12, 20, \ldots, 92\}$ |
| sci-Plex3 transfer | L1000 fitting data; no sci-Plex3 training | 24 h; 10 µM |
| dyngen-static / experimental GRN benchmark | Static expression; no time axis | Held-out cells / reference edges |

### Supplementary Table 4 | Perturbation-prediction comparators

Chemical benchmarks use PRnet, CMonge, ChemCPA, STATE and ExPO; knockout benchmarks use CPA, biolord and PerturbNet. MLP, LinearTime and Train Mean cover all three datasets. The two readouts follow the shared construction in Methods.

| Method | Perturbation representation | Time handling or adaptation |
| --- | --- | --- |
| PRnet [5] | 1,024-dimensional FCFP4 | Pooled visible times; no explicit time scalar; target-time query control |
| CMonge [6] | Chemical descriptors | Pooled visible times; no explicit time scalar; target-time query control |
| ChemCPA [7] | RDKit descriptors | Pooled visible times; fixed unit dose; no explicit time scalar; target-time query control |
| STATE [8] | 2,048-dimensional Morgan fingerprints | Fine-tuned ST-HVG-Tahoe; no explicit time scalar; time-specific query control |

| Method | Perturbation representation | Time handling or adaptation |
| --- | --- | --- |
| ExPO [9] | SMILES encoded by ChemBERTa | Target is the Level 3 treated minus matched-control difference scaled by training per-gene s.d. (no centring); physical time and log(dose+0.001) normalized to the training range with 16 Fourier frequencies; LoRA (rank 8, $\alpha = 16$) on the upper three of six backbone layers; predictions rescaled and added to the readout's control (projected under forward-looking, measured under response) |
| MLP [10] | Chemical features or 10-dimensional control-PCA gene features | Three-branch predictor; no explicit time scalar; time-specific query control |
| CPA [11] | 10-dimensional control-PCA target-gene features | Single model on pooled visible simulation times; no explicit time scalar; target-time query control |
| biolord [12] | 10-dimensional target-gene PCA attributes | Single model on pooled visible simulation times with a continuous-time ordered attribute (forward-looking readout only; no test-time control input) |
| PerturbNet [13] | 10-dimensional target-gene PCA features | Single VAE and conditional flow on pooled visible simulation times; target-time query control |
| LinearTime | UniPert for compounds; control-PCA features for knockouts | Ridge regression on features $[C(t), m, t]$ (L1000) or $[m, t, mt]$ (single-cell benchmarks); $\alpha \in \{10^{-3}, \ldots, 10^{3}\}$ by five-fold perturbation-grouped cross-validation on macro response MSE, features standardized within each fold, unpenalized intercept, refitted on the visible fitting pool; one deterministic fit per fold × held-out time, with three seeded residual clouds centred on the predicted mean for single-cell populations and projected controls resampling the two nearest visible times |
| Train Mean [14, 15] | No perturbation features | One global mean of all visible training treated samples per fold |

Trajectory models enter on the measured-perturbation × unmeasured-time task: scNODE [16] and MIOFlow [17] fit each measured perturbation's visible series separately and integrate from its latest visible time, covering all measured-perturbation series in Parse-Epi and all nine dyngen-KO systems with three seeds; Sagittarius [18] uses drug embeddings and continuous time in the official LINCS pipeline, covering all 16 L1000 fold × held-out-time settings with three seeds.

### Supplementary Table 5 | Static-network inference comparators

| Method | Expression input | Prior used | Edge output |
| --- | --- | --- | --- |
| Kairos-GRN | Expression | dyngen-static: none (all genes are candidate regulators); experimental: CellOracle's chromatin-accessibility base GRN (Supplementary Note 2.4) | Signed learned interaction matrix |
| CellOracle [19] | Spliced counts | Experimental: base GRN | Signed; neighbour smoothing and bagged ridge |
| RegVelo [20] | Spliced and unspliced counts | None | Signed; dyngen-static only |
| GENIE3 [21] | Expression and candidate TFs | None | Unsigned random-forest importance |
| GRNBoost2 [22] | Expression and candidate TFs | None | Unsigned boosting importance |
| DeepSEM [23] | Expression | None | Absolute weights; ten-seed ensemble |
| WGCNA [24] | Expression | None | Unsigned sixth-power topological overlap |
| Pearson; Spearman | Expression | None | Pairwise correlations |

All methods use the same non-self candidate edges, and signed metrics apply to the methods that return signed edges. For dyngen-static, each metric is first summarized by the median across model seeds within a network and then by the median across the five networks of each topology; methods are ranked within each topology and ranks are averaged across six topologies. Experimental GRN benchmark ranks are averaged across datasets (Supplementary Fig. 7).

### Supplementary Table 6 | Mechanism modules, gene sets and expected directions

Modules, Hallmark programmes and expected directions were defined from the Drug Repurposing Hub [25], MSigDB Hallmark v2024.1 [26], PROGENy [27] and the cited experimental literature.

| Module | Drug classes | Gene set | Expected direction | Key references |
| --- | --- | --- | --- | --- |
| MEK inhibitors → MPAS | `MEK inhibitor` | `DUSP4`, `DUSP6`, `CCND1` (3 landmarks) | −1 (down) | [28] |
| Topo/MDM2 inhibitors → p53 targets | `Topoisomerase inhibitor`, `MDM inhibitor` | `CDKN1A`, `FAS`, `PMAIP1`, `DDB2` | +1 (up) | [29] |
| Topo/MDM2 inhibitors → G2/M | `Topoisomerase inhibitor`, `MDM inhibitor` | `HALLMARK_G2M_CHECKPOINT` (48 landmarks) | −1 (down) | [30] |

| **Module** | **Drug classes** | **Gene set** | **Expected direction** | **Key references** |
| --- | --- | --- | --- | --- |
| mTOR inhibitors → ATF4 targets | `MTOR inhibitor` | `DDIT4`, `PHGDH`, `MTHFD2`, `CHAC1`, `TRIB3` | $-1$ (down) | [31, 32] |
| HDAC inhibitors → Estrogen-early | `HDAC inhibitor` | `HALLMARK_ESTROGEN_RESPONSE_EARLY` (30 landmarks) | $-1$ (down) | [33] |
| HSP90 inhibitors → HSF1 targets | `HSP inhibitor` | `HSPA1A`, `DNAJB1`, `BAG3`, `HSPA8` | $+1$ (up) | [34, 35] |
| HMGCR inhibitors → SREBP2 targets | `HMGCR inhibitor` | `HMGCR`, `HMGCS1`, `INSIG1`, `FDFT1` | $+1$ (up) | [36, 37] |
| GR agonists → TSC22D3 | `Glucocorticoid receptor agonist` | `TSC22D3` (GILZ) | $+1$ (up) | [38] |
| CDK inhibitors → E2F targets | `CDK inhibitor` | `HALLMARK_E2F_TARGETS` (landmark overlap) | $-1$ (down) | [39] |

### Supplementary Table 7 | Notation

| **Symbol** | **Meaning** |
| --- | --- |
| $G$; $i$, $j$ | number of genes; receiver and sender gene |
| $x \in \mathbb{R}^G$, $b$ | expression centred on $b$, the equal-weighted mean of visible training controls over times |
| $T_p(t)$, $C(t)$; $\hat{T}_p(t)$, $\hat{C}(t)$ | measured and predicted treated and untreated populations ($p = 0$ untreated) |
| $\mu[\cdot]$, $\Delta_p(t)$ | population mean; response $\mu[T_p(t)] - \mu[C(t)]$ |
| $\tau(t)$; $\Phi_\theta^{s \to t}$ | clock (Supplementary Table 8); flow map from $\tau(s)$ to $\tau(t)$ |
| $f_\theta$, $\rho_\theta$ | perturbation-conditioned gene-interaction vector field; shared receiver |
| $W$ | signed interaction matrix, receiver $\times$ sender |
| $\phi_j$, $e_j$ | gene-specific encoder; gene identity |
| $h_p$, $\pi_i(p)$, $M_i(p)$ | field descriptor of perturbation $p$; perturbation input at gene $i$; mask |
| $g_r$, $k$, $\kappa$ | retrieval descriptor; number of neighbours; temperature |
| $\mathcal{E}_V$ | energy distance (V-statistic), the training loss |
| $\sigma_q^2$, $\omega_\ell$ | response scale; weight of visible interval $\ell$ |
| $F_{j \to i}$, $F_{j \to i}^C$; $s_i$, $u_i$, $\varepsilon_i$ | perturbation and control flow; self term, direct perturbation term, first-order residual |
| $H$, $\Gamma$ | noise-corrected control-drift energy; transfer gain |
| $W^{\mathrm{GRN}}$, $R$ | Kairos-GRN edge score; fixed routing matrix |

### Supplementary Table 8 | Settings and compute

| **Setting** | **Specification** |
| --- | --- |
| Gene and descriptor dimensions | L1000: 978 genes / 256 features; Parse-Epi: 2,000 / 256; dyngen-KO: 500 / 1 |
| Clock $\tau(t) = \log(1 + t/t_0)$ | $t_0 = 6$ h in L1000 and Parse-Epi; $t_0 = 8$ simulation units in dyngen-KO |

| **Setting** | **Specification** |
| --- | --- |
| Integration | RK4; step density 32, with five dyngen-KO seed-2 fits at density 64 (first converging system, folds 1 and 3; first cycle system, folds 2–4); half-step tolerance $10^{-3}$; FP32 |
| Population sampling | 32 training particles per endpoint; 512 inference particles in Parse-Epi and 64 in dyngen-KO. Half of dyngen-KO steps instead use eight origin particles. L1000 uses one condition mean. |
| Optimization | Adam, learning rate $10^{-3}$, gradient clip 1, 900 updates, terminal weights; up to eight treated conditions plus control intervals per update |
| Regularization | $0.01\Vert v\Vert_2^2$ on the receiver output layer; $10^{-4}G^{-2}\sum_{i\neq j} W_{ij}^2$ on off-diagonal interactions |
| Loss weight | $w_E = 3$ on the energy distance |
| Software and hardware | Python 3.12 and PyTorch 2.5.1; NVIDIA GPUs |

Layer widths are specified by equations (S1)–(S5). Derivative computation scales as $O(BG^2C)$ ($C = 8$), with $O(G^2)$ parameter memory. Integration-density and training-budget sensitivity is shown in Supplementary Fig. 5d.

### Supplementary Table 9 | Additional metrics

$\Delta$PCC, MSE and their DEG versions are defined in Methods and equation (S9); $\mathrm{MMD}^2$ is defined in Methods. The metrics below are used in the Supplementary Figures and in the network panels.

| **Metric** | **Definition and scope** |
| --- | --- |
| Direction accuracy | Fraction of genes with matching response sign, equation (S9), with $\mathrm{sign}(0) = 0$ |
| Next-step direction accuracy | Direction accuracy of $\Delta(t_{\mathrm{held}}) - \Delta(t_{\mathrm{prev}})$ over the 50 genes with the largest measured change, given $\Delta(t_{\mathrm{prev}})$ |
| Centroid PCC accuracy | Fraction of off-diagonal candidates with $r_{ii} > r_{ij}$ after centring predictions and measurements over perturbations; ties count one-half |
| Top1 retrieval | Fraction of queries whose correct perturbation attains the maximal PCC; a tie among $k$ maxima contributes $1/k$ |
| AUPRC/random | Average precision divided by true-edge density $\pi$ over non-self candidate edges (PRROC 1.3.1 interpolated AUPRC on the experimental datasets [40]) |
| AUROC | Area under the ROC curve over the same candidate edges, ties 0.5 |
| EPR@100 | Top-100 edge precision divided by $\pi$; random 1.0 |
| Balanced sign accuracy | $\frac{1}{2}(\mathrm{acc}_+ + \mathrm{acc}_-)$ over signed edge calls; random 0.5 |

Independent units are parent compounds (L1000 269, Parse-Epi 85), dyngen-KO systems (9), dyngen-static networks (30) and experimental scRNA-seq datasets (7); confidence intervals are 2,000 paired bootstrap resamples over independent units.

### Supplementary Note 1 | Model definition and training

#### 1.1 Vector field

Notation is listed in Supplementary Table 7 and settings in Supplementary Table 8. Equal-weighted means of visible training controls across times define $b \in \mathbb{R}^G$; integration uses $x = x_{\mathrm{expr}} - b$, with $b$ restored after prediction. The signed, directed matrix $W$ is indexed receiver by sender. Its linear skip path is

$$r_i = \sum_{j=1}^{G} W_{ij} x_j, \tag{S1}$$

parallel to gene-specific bias-free $1 \to 2 \to 8$ GELU encoders:

$$\phi_j(x_j)_c = \sum_{h=1}^{2} V_{jhc}\,\mathrm{GELU}(U_{jh} x_j), \quad c = 1, \ldots, 8, \qquad m_{ic} = \sum_{j=1}^{G} W_{ij} \phi_j(x_j)_c. \tag{S2}$$

Two trainable $G \times 8$ lookup tables form gene identities $e$ (rows $e_j$) through one fixed co-expression propagation step:

$$e = e_{\mathrm{base}} + 0.2\big(\tilde{H} e_{\mathrm{pos}} L + \mathbf{1} c_e^\top\big), \qquad \tilde{H} = D_H^{-1/2}(H + I) D_H^{-1/2}, \tag{S3}$$

where $D_H = \mathrm{diag}((H + I)\mathbf{1})$, and $L \in \mathbb{R}^{8 \times 8}$ and $c_e \in \mathbb{R}^8$ are learnable. $H$ retains up to 20 neighbours per gene with absolute Pearson correlation $> 0.4$ on visible training expression, weighted by $|r|$; constant genes have no cross-gene edges.

Training-standardized field descriptors $h_p \in \mathbb{R}^{D_h}$ ($D_h = 256$ UniPert for compounds, 1 for knockouts) are projected by bias-free $B \in \mathbb{R}^{8 \times D_h}$. The mask $M_i(p)$ is 1 for all genes under chemical perturbations and only at the knockout target under genetic perturbations; controls have $\pi = 0$:

$$\pi_i(p) = M_i(p) B h_p, \qquad n_i = \sum_j W_{ij} \pi_j + \pi_i. \tag{S4}$$

With $\mathrm{Rep}_4$ repeating each message channel four times, bias-free shared receiver weights $w_x, v \in \mathbb{R}^{32}$ and $B_E, B_P \in \mathbb{R}^{32 \times 8}$ define

$$\begin{aligned} f_i(x, p) &= r_i + v^\top \,\mathrm{GELU}(w_x \odot \mathrm{Rep}_4(m_i) + B_E (We)_i + B_P n_i)\,, \\ \frac{\mathrm{d}x_i}{\mathrm{d}\tau} &= f_i(x, p). \end{aligned} \tag{S5}$$

Equation (S5) is the receiver $\rho_\theta$ of Methods equation (3) written out; $r_i$ is the expression channel of the message. Because the encoders are bias-free and $\mathrm{GELU}(0) = 0$, the identity term $B_E(We)_i$ is what gives the field a non-zero velocity at the centred reference, so that untreated cells can drift from it. For a chemical, $\pi_j = u_p$ for every gene, so $n_i = (1 + \sum_j W_{ij}) u_p$ (Methods).

#### 1.2 Training objective

The objective is described in Methods (Learning the vector field from unpaired temporal snapshots); here its fixed scales are specified. Let $\mathcal{O}$ contain the eligible visible treated condition–time observations, with treated mean $\mu_p(t)$ and matched control mean $c_p(t)$. Let $\mathcal{P}_\ell$ contain conditions available at both endpoints of adjacent visible interval $\ell = [t_\ell, t_{\ell+1}]$. Then

$$
\begin{aligned}
\sigma_q^2 &= \max\left\{ \frac{\sum_{(p,t)\in\mathcal{O}} \|\mu_p(t) - c_p(t)\|_2^2}{|\mathcal{O}|G}, 10^{-4} \right\}, \\
a_\ell &= \frac{\sum_{p\in\mathcal{P}_\ell} \|\mu_p(t_{\ell+1}) - \mu_p(t_\ell)\|_2^2}{|\mathcal{P}_\ell|G}.
\end{aligned}
$$

For $L$ intervals, set $\bar{a} = L^{-1}\sum_\ell a_\ell$ and $\epsilon = \max(0.01\bar{a}, 10^{-8})$; the weights $\omega_\ell \propto 1/\max(a_\ell, \epsilon)$ are normalized to mean 1. The scale $\sigma_q$ makes losses comparable across datasets with very different response magnitudes, and the weights $\omega_\ell$ balance later, smaller intervals against the large early changes. A draw $Z = (\ell, \mathcal{B}, X, Y)$ selects an interval, a condition batch and independent source and endpoint samples. Its energy-distance loss is

$$
\mathcal{L}(Z) = \frac{w_E}{|\mathcal{B}|\,\sigma_q} \sum_{p\in\mathcal{B}} \mathcal{E}_V\left(\{b + \Phi_\theta^{s\to t}(x - b; p) : x \in X_p\}, Y_p\right), \qquad w_E = 3,
$$

where $w_E$ is a fixed weight on the energy distance. The treated loss $\mathcal{L}_T$ is $\mathcal{L}(Z)$ for a treated draw and the control loss $\mathcal{L}_C$ is $\mathcal{L}(Z)$ for a control draw ($p = 0$). The objective of one update is

$$
\mathcal{J} = \omega_\ell \mathcal{L}_T + \mathcal{L}_C + 0.01\|v\|_2^2 + 10^{-4}G^{-2} \sum_{i\neq j} W_{ij}^2,
$$

with $v$ the receiver output layer. Control draws carry no interval weight. Intervals are sampled uniformly and independently for the treated and control branches. Eight eligible treated conditions are sampled without replacement, or with replacement if fewer are available. L1000 draws eight matched control series in the same way; Parse-Epi and dyngen-KO draw one control-population pair. Single-cell source and destination samples are independent: Parse-Epi samples 32 cells, with replacement only for smaller pools; dyngen-KO samples up to 32 without replacement. Bulk populations are singleton condition means.

In dyngen-KO, with probability 1/2 the treated draw is instead a shared-origin transition: a destination is sampled uniformly from visible treated times, eight training conditions are sampled, and up to eight source cells at $t = 0$ and endpoint cells are drawn per condition. These draws have weight 1, while the other half retain adjacent-interval weights $\omega_\ell$. An independent adjacent control draw is retained at every update. Source and endpoint populations are compared as distributions.

**One update.** Draw $\ell$ independently for the treated and control branches, sample up to eight treated conditions and the control population, integrate both branches with RK4 from source to endpoint time (using $\pi(p)$ for treated and $\pi = 0$ for control draws), evaluate $\mathcal{J}$ and take one Adam step. Repeat for 900 updates and keep the terminal weights.

#### 1.3 Start states and retrieval

UniPert descriptors[41] are standardized per column on visible training compounds and $L_2$-normalized per row. Retrieval uses UniPert alone in both datasets, with nine $(k, \kappa)$ candidates minimizing mean $1 - \mathrm{PCC}$ in three parent-grouped folds. In L1000, all folds selected $k = \mathrm{all}$ and $\kappa = 0.1$, so the start is a similarity-weighted average over all training compounds.

L1000 starts from the retrieved mean plus the visible control mean. Parse-Epi constructs 512 particles by sampling donor compounds and cells with retrieval weights, subtracting donor means and recentring residuals to zero; control particles are recentred to the visible training control mean. Unmeasured dyngen-KO knockouts start from 64 unperturbed cells at $t = 0$ with the target mask.

#### 1.4 Component variants

Four variants were evaluated with the same folds, start states, metrics and 900-update budget, each changing one element (Supplementary Fig. 5):

1. **LinearField**: the linear-field version of Kairos. It replaces the gene-interaction field with a ridge regression ($\alpha = 1.0$) of the velocity on the start state and perturbation descriptor, fitted to visible training intervals (optimal-transport-paired cells for Parse-Epi and dyngen-KO, with the start state represented by 16 training principal components; response difference quotients for L1000), and extrapolates one step from the start. It has a treated branch only. The component summaries in Supplementary Fig. 5a,b add the linearly projected control; the paired field comparison in panel c instead adds the Kairos-predicted control to isolate the field contribution.
2. **No gene identity**: removes the gene-identity branch $e$ and retains the gene-specific encoders, $W$ and the energy-distance loss.
3. **Eight particles**: reduces the training particle count per endpoint from 32 to 8 in dyngen-KO and Parse-Epi.
4. $W$ **replaced by a dense mixer**: keeps each gene's self-coupling, removes the off-diagonal $W$ and mixes genes through one shared dense multilayer perceptron (flatten $\rightarrow$ linear $\rightarrow$ GELU $\rightarrow$ zero-initialized linear, approximately $G^2$ parameters, comparable to $W$).

Gene sets follow Supplementary Note 3.

#### 1.5 Settings for a new dataset

The settings of Supplementary Table 8 transfer across the three datasets used here, which differ in gene count, population size and time grid, and the following starting points follow from the variant and sensitivity analyses in Supplementary Fig. 5. Two visible time points per perturbation series are enough to define an interval for training; a shared unperturbed origin, where the assay provides one, additionally supplies start states for perturbations with no early measurement of their own. Retrieval parameters $(k, \kappa)$ are selected by parent-grouped cross-validation inside the visible pool, starting from a similarity-weighted average over all training compounds ($k = \text{all}$, $\kappa = 0.1$). Thirty-two training particles per endpoint are used for population scoring, the 900-update budget with terminal weights requires no validation split, and RK4 density 32 is the default for training and inference; the effect of each setting is shown in Supplementary Fig. 5.

### Supplementary Note 2 | Interaction flow and the evaluation of learned interactions

#### 2.1 Definition and computation

Interaction flow attributes a predicted velocity difference to edges of $W$ and identifies the interactions that carry a change in the model. It assigns each part of the velocity difference to edges, to the self term or to the local perturbation input. Flow uses the same full message space as the dynamics (Methods; the interaction-flow schematic below). Define $z_j^T = [x_j^T; \phi_j(x_j^T); e_j; \pi_j]$ and $z_j^C = [x_j^C; \phi_j(x_j^C); e_j; 0] \in \mathbb{R}^{25}$, local input $o_i = [0_{17}; \pi_i]$, aggregated inputs $\eta_i^T = \sum_j W_{ij} z_j^T + o_i$ and $\eta_i^C = \sum_j W_{ij} z_j^C$, and $\Delta z_j = z_j^T - z_j^C$. With $\rho_\theta$ the complete receiver of equation (S5), $f_i^T = \rho_\theta(\eta_i^T)$ and $f_i^C = \rho_\theta(\eta_i^C)$. The midpoint gradient is $\chi_i = \nabla \rho_\theta((\eta_i^T + \eta_i^C)/2)$, evaluated in aggregated message space. Define

$$
\begin{aligned}
F_{j \to i} &= W_{ij} \langle \chi_i, \Delta z_j \rangle \quad (j \neq i), \\
s_i &= W_{ii} \langle \chi_i, \Delta z_i \rangle, \qquad u_i = \langle \chi_i, o_i \rangle, \\
\varepsilon_i &= f_i^T - f_i^C - \sum_{j \neq i} F_{j \to i} - s_i - u_i.
\end{aligned}
\tag{S6}
$$

Thus $s_i$ is the self contribution, $u_i$ the local direct perturbation contribution and $\varepsilon_i$ the first-order residual. Propagated perturbation channels belong to edge terms, or to $s_i$ for self-routing, and are separate from $u_i$. Identity-channel differences vanish because identities are shared.

*Numerical check.* The straight-line construction below is analogous to the path of integrated gradients [42], here taken in aggregated message space; it checks the midpoint approximation, and interaction flow itself remains the midpoint expression of equation (S6). Replacing $\chi_i$ by the line-averaged gradient $\bar{\chi}_i = \int_0^1 \nabla \rho_\theta(\eta_i^C + \alpha(\eta_i^T - \eta_i^C)) \, \mathrm{d}\alpha$ gives the exact identity $f_i^T - f_i^C = \langle \bar{\chi}_i, \eta_i^T - \eta_i^C \rangle$. The midpoint relative residual is $\|\varepsilon\|_2 / \max(\|f^T - f^C\|_2, 10^{-12})$, and 8- and 16-point Gauss–Legendre quadrature estimate the line integral. The algebraic closure of (S6) and the agreement between the midpoint and line-averaged gradients were checked on all L1000 models and double-hold-out queries; 16-point quadrature reproduces the exact decoder difference. Control flow uses the line-averaged gradient between the centred reference and control messages, retaining the reference velocity $\rho_\theta(\eta_i^{\mathrm{ref}})$ and self contribution separately from cross-gene edges.

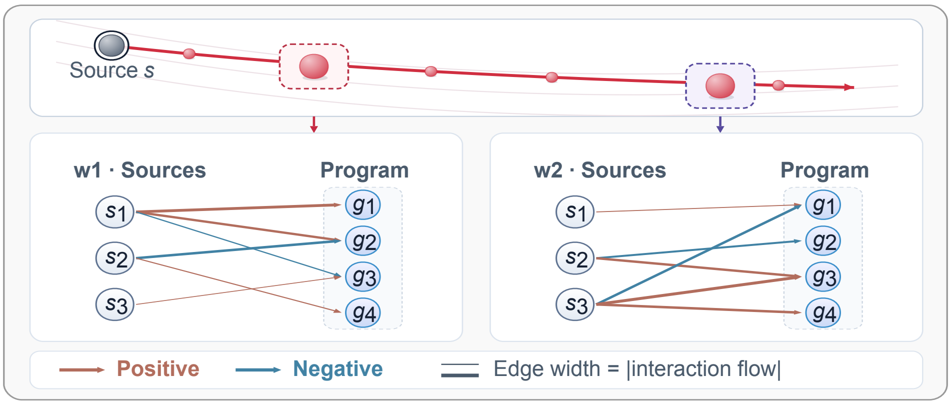



**Interaction-flow schematic.** Red and blue edges represent positive and negative flow; width encodes absolute flow.

#### 2.2 Edge-deletion tests

In trained models, the top $k \in \{4, 16, 64, 256, 1024\}$ non-self edges $\mathcal{S}$ ranked by $|F|$, gradient $\times$ input, static $|W|$ or receiver-degree- and $|W|$-decile-matched random selection are zeroed. The relative programme-velocity change is

$$\delta(\mathcal{S}) = \frac{\sum_{q \in \mathcal{Q}} |\nu_q^{(-\mathcal{S})} - \nu_q|}{\sum_{q \in \mathcal{Q}} |\nu_q|}, \tag{S7}$$

where $\nu_q$ is the velocity of programme $q$, averaged over its genes, at a fixed state and $\mathcal{Q}$ runs over evaluated programme–state pairs. States are held fixed. Channel selectivity compares deletion of the 16 highest control-flow or perturbation-flow edges on control-drift and perturbation-drift velocities (Fig. 5d and its Source Data). Gradient $\times$ input differentiates the programme-velocity difference with respect to each non-self edge and multiplies by that edge weight at the unchanged states; its absolute magnitude supplies the deletion ranking.

#### 2.3 Regulatory evaluation

dyngen-KO recovery scores off-diagonal $W$ over $100 \times 499 = 49{,}900$ candidate TF-to-gene edges. Knockout-flow hits lie on true simple directed paths of $\leq 2$ steps from the knocked-out TF. Static comparisons use same-receiver top-$|W|$ edges. For top-16, -64 and -256 edge sets, odds ratios use four receiver-degree- and $|W|$-decile-matched random draws, and a 0.5 Haldane correction. L1000 STRING enrichment uses the human v12.0 [43] physical interactions at combined score $\geq 700$, mapped to preferred symbols after removing unmapped pairs, self-pairs and duplicates (86,519 undirected pairs, symmetrized). Nulls draw, without replacement, nonzero off-diagonal $W$ edges from the same joint decile stratum of sender out-degree, receiver in-degree and the visible-training mean expression of both endpoints; hit counts over 1,000 draws give the null rate, and intervals come from 2,000 parent bootstrap resamples. Reproducibility compares cross-seed source-flow correlations for the same query with those for different compounds at the same time and with sender-permuted profiles.

#### 2.4 Kairos-GRN for static network inference

Kairos-GRN is an extension for benchmarks that provide only static expression. It reuses the message-routing design of Kairos in a masked reconstruction task, without time integration or perturbation inputs (the static-network schematic below). The encoder uses standardized log-transformed counts, whereas the reconstruction target uses standardized raw counts. For counts $n_{cj}$ in cell $c$, training-only moments define

$$s_{cj} = \frac{\log(1 + n_{cj}) - \mu_j^{\mathrm{log}}}{\sigma_j^{\mathrm{log}}}, \qquad y_{cj} = \frac{n_{cj} - \mu_j^{\mathrm{raw}}}{\sigma_j^{\mathrm{raw}}},$$

with population standard deviations floored at $10^{-4}$. A bias-free gene-specific $1 \to 2 \to 7$ GELU encoder gives $z_{cj} = [s_{cj}; \phi_j(s_{cj})] \in \mathbb{R}^8$. Gene identity $e_i \in \mathbb{R}^8$, smoothed over training co-expression, enters only the target decoder. The shared mediator map preserves the first, raw-source channel and adds a residual transformation of the other seven:

$$\psi(u) = \begin{bmatrix} u_1 \\ u_{2:8} + B_2 \,\mathrm{GELU}(B_1 u_{2:8} + b_1) \end{bmatrix}, \quad B_1 \in \mathbb{R}^{32 \times 7},\ B_2 \in \mathbb{R}^{7 \times 32},\ b_1 \in \mathbb{R}^{32}.$$

For fixed routes $R \in \mathbb{R}^{G \times F}$ and signed mediator-to-target weights $W^{\mathrm{TF}} \in \mathbb{R}^{F \times G}$, target self-expression is removed before applying $\psi$:

$$\begin{aligned} u_{cfi}^{(-i)} &= \sum_{j \neq i} R_{jf} z_{cj}, & q_{ci} &= \sum_f W_{fi}^{\mathrm{TF}} \psi(u_{cfi}^{(-i)}), \\ \hat{y}_{ci} &= q_{ci,1} + v_R^\top \,\mathrm{GELU}(B_R[q_{ci}; e_i]). \end{aligned} \tag{S8}$$

Here $q_{ci} \in \mathbb{R}^8$, $B_R \in \mathbb{R}^{32 \times 16}$ and $v_R \in \mathbb{R}^{32}$. The first channel $q_{ci,1}$ preserves linear propagation; $B_2$ and $v_R$ are initialized to zero. Predictions return to the count scale as $\mu_i^{\mathrm{raw}} + \sigma_i^{\mathrm{raw}} \hat{y}_{ci}$.

Kairos-GRN is trained separately from Kairos. For dyngen-static, $F = G$, $R = I$ and $W^{\mathrm{TF}} = \tanh \Theta$, with $\Theta$ initialized from $\mathcal{N}(0, 0.02^2)$, so no prior is used. In the experimental GRN benchmark, canonical TFs have identity routes. PPIs are the human and mouse STRING v11 [44] networks distributed with the BEELINE priors, matched to genes by exact preferred symbol with a unique upper-case fallback and ambiguous matches excluded. If $\beta_{jf}$ indicates a retained PPI between a non-TF gene $j$ and TF $f$, the route is $R_{jf} = 0.25\beta_{jf}/\sqrt{d_j d_f}$, with $d_j = \sum_f \beta_{jf}$ and $d_f = \sum_j \beta_{jf}$; all other PPI routes are zero. The PPI lets a non-TF gene pass its expression signal through a TF it physically interacts with; the scored TF–target edges are learned in $W^{\mathrm{TF}}$. Chromatin-accessibility support from the CellOracle base GRNs (human: hg19 promoter GimmeMotifs v5 TF information; mouse: mm9 ATAC atlas TSS and Cicero peaks) gates $\tanh \Theta$ to permitted TF–target entries, while $\Theta$ is initialized to 0.02 times the prior magnitude; edge signs remain learnable. The exported structural score is $W^{\mathrm{GRN}} = RW^{\mathrm{TF}}$, indexed source by target with its diagonal set to zero.

A Bernoulli(0.15) mask selects reconstruction targets (at least one per cell), resampled each epoch and fixed on the 20% validation split. For selected entries $\mathcal{M}_e$ at epoch $e$ and permitted weight entries $\mathcal{A}$, the objective is

$$L_e = \frac{1}{|\mathcal{M}_e|} \sum_{(c,i)\in\mathcal{M}_e} (y_{ci} - \hat{y}_{ci})^2 + \lambda_e \,\mathrm{mean}_{(f,i)\in\mathcal{A}} \,|W^{\mathrm{TF}}_{fi}|.$$

Using the first training mask at initialization, $\lambda_0 = 0.05\|\nabla_\Theta L_{\mathrm{rec}}\|_2 / \max(\|\nabla_\Theta L_{\mathrm{sparse}}\|_2, 10^{-12})$. Set $\lambda_e = 0$ for the first 30 epochs, then $\lambda_e = \lambda_0 \min((e - 30)/60, 1)$. Training runs for 100 epochs with Adam (learning rate 0.02, gradient clip 5); batches of 256 accumulate gradients before one update per epoch. Validation reconstruction MSE selects the checkpoint.

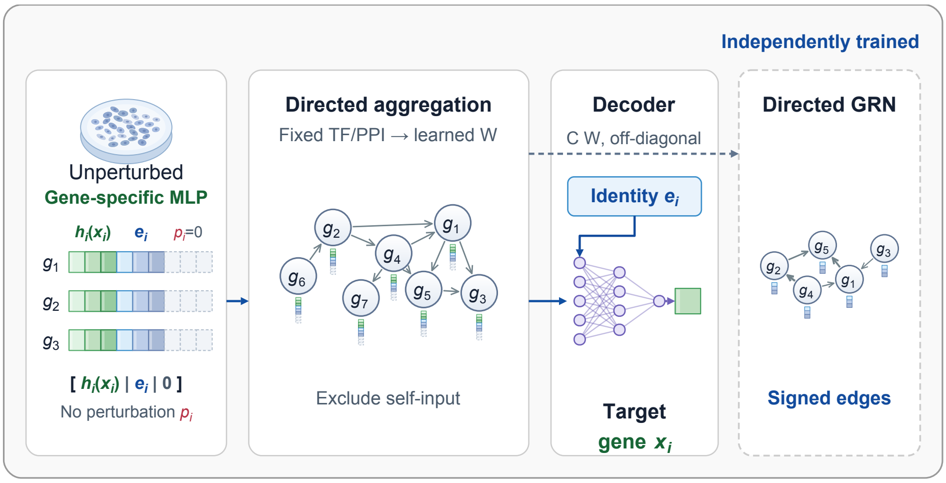


**Static-network inference schematic.** A separately trained masked-expression model excludes target self-input and uses target identity in its decoder; signed edges are derived from the learned interaction matrix.

### Supplementary Note 3 | Benchmark protocol

Datasets and scoring units are listed in Supplementary Table 2, visible and query times in Supplementary Table 3 and comparators in Supplementary Tables 4 and 5. This note gives the data processing behind the hold-outs described in Methods.

L1000 structures were standardized in RDKit by salt stripping, tautomer canonicalization and InChIKey parent grouping. Test parents required complete 6, 24 and 48 h series. The two tasks with unmeasured compounds (double hold-out and compound hold-out) share the same 269 test parents, and the two held-out times use the same test set; the time hold-out task scores the 2,931 parents that are measured at visible times in each fold's fitting pool and complete at the held-out time. Incomplete non-test compounds contribute visible training profiles. A visible validation subset of 20% of the remaining complete parents joins the fitting pool, or serves for checkpoint selection where a method's official procedure selects on validation data.

Parse-Epi retains 88 drug entries, with 85 parent compounds as independent units. Cell-level quality control kept cells with at least 500 detected genes, at least 1,000 UMIs and a mitochondrial UMI fraction of at most 20% (`MT-` genes). Each fold $\times$ held-out time has its own 2,000-gene HVG set selected on visible training cells, and all Parse-Epi analyses, including lineage, programme, screening, variant and flow analyses, use these fold-specific gene sets; Hallmark programmes are scored on their overlap with the fold's gene set. For lineage-resolved scoring, a two-component Gaussian mixture fitted to epithelial-minus-myeloid marker scores of visible training DMSO cells labels cells A549-like at posterior $\geq 0.5$ and THP-1-like otherwise.

Each dyngen-KO fold holds out 25 of the 100 knockout targets and trains on the remaining 75 without validation. dyngen-static networks split cells 80%/20% stratified by simulation-time decile, with spliced counts scaled by the 99th percentile of training spliced-plus-unspliced counts. The experimental scRNA-seq datasets are paired with ChIP-seq reference networks, annotated transcription factors and highly variable genes.

### Supplementary Note 4 | Metrics, modules and statistics

Metric definitions are listed in Supplementary Table 9.

#### 4.1 Differentially expressed genes and population bases

For predicted and measured responses $u, v$ relative to $C_{\text{obs}}(t)$ over genes $S$, define

$$
\begin{aligned}
\text{PCC}(u, v) &= \frac{\langle u - \bar{u}, v - \bar{v} \rangle}{\|u - \bar{u}\|_2 \|v - \bar{v}\|_2}, \\
\text{MSE}(u, v) &= \frac{1}{|S|} \sum_{g \in S} (u_g - v_g)^2, \\
\text{DA}(u, v) &= \frac{1}{|S|} \sum_{g \in S} \mathbf{1}\{\text{sign}(u_g) = \text{sign}(v_g)\}.
\end{aligned}
\tag{S9}
$$

with $\text{sign}(0) = 0$ and undefined correlations recorded as NA. L1000 selects per-query differentially expressed genes $S_{\text{DEG}}$ by two-sided $t$-test against project-matched DMSO at Benjamini–Hochberg $q < 0.05$ [45], or the top 50 genes by $|\Delta|$ if fewer than five pass; Parse-Epi selects $S_{\mathrm{DEG}}$ in the same way by Welch $t$-tests of treated against same-time DMSO cells in the scored population, and DEG metrics are scored for every method.

Single-cell populations are compared in a 50-dimensional principal-component space (PCA50) by the unbiased $\mathrm{MMD}^2$ defined in Methods. Both the primary and lineage-resolved PCA50 bases are fitted on all measured cells within the corresponding population. For Parse-Epi and dyngen-KO, predicted and measured response vectors are separately centred over perturbations within each evaluation context before centroid PCC accuracy and Top1 retrieval are computed; both are averaged over perturbations (Extended Data Fig. 4e,f)[15].

#### 4.2 Mechanism modules, programmes and screening

For module $m$ with landmark set $G_m$ and expected sign $\delta_m \in \{+1, -1\}$ (Supplementary Table 6), each parent compound $p$ receives the score $s_m(p) = \delta_m |G_m|^{-1} \sum_{g \in G_m} \Delta_{p,g}$. The scorecard (Fig. 3e) uses six mechanism–programme pairs: MEK inhibitors $\to$ MPAS (A549); topoisomerase/MDM2 inhibitors $\to$ p53 targets and $\to$ G2/M; mTOR inhibitors $\to$ ATF4 targets (down); sorafenib $\to$ ATF4 targets (up; sorafenib induces ATF4-dependent DDIT4 and an ER-stress response with ATF4 and CHAC1 induction [46, 47]), in A549 and MCF7; and HDAC inhibitors $\to$ estrogen-early (MCF7), each at both held-out times. All 20 resulting slots are listed in the Source Data for Fig. 3.

Programme trajectories average $\Delta(t)$ over 12 Hallmark sets. In L1000 these are `E2F_TARGETS`, `G2M_CHECKPOINT`, `MTORC1_SIGNALING`, `P53_PATHWAY`, `TNFA_SIGNALING_VIA_NFKB`, `HYPOXIA`, `ESTROGEN_RESPONSE_EARLY`, `MYC_TARGETS_V1`, `UNFOLDED_PROTEIN_RESPONSE`, `CHOLESTEROL_HOMEOSTASIS`, `KRAS_SIGNALING_UP` and `OXIDATIVE_PHOSPHORYLATION`; in Parse-Epi they are the first seven together with `INTERFERON_GAMMA_RESPONSE`, `INTERFERON_ALPHA_RESPONSE`, `INFLAMMATORY_RESPONSE`, `APOPTOSIS` and `EPITHELIAL_MESENCHYMAL_TRANSITION`. Standardized class-effect profiles use classes with at least four compounds and subtract the all-compound mean before dividing by the between-compound standard deviation. For a predicted programme curve $y(t)$ with net change $D = y(48) - y(6)$, the half-change time $t_{1/2}$ is the earliest hour satisfying $\mathrm{sign}(D)[y(t) - y(6)] \geq |D|/2$. Hourly curves over 6–48 h use the trained models and the response $\hat{\Delta}(t) = \mu[\hat{T}_p(t)] - \mu[\hat{C}(t)]$, integrated from the nearest visible start state without correction towards later observations. Responsiveness is assessed separately from this net change: in Parse-Epi, the absolute predicted response at the held-out time must reach the programme-specific median across all 88 entries; in L1000, the absolute predicted 24 h response must reach the median across all compound–programme slots within that cell line. Below-threshold timing tiles are grey.

In Parse-Epi screening, synonymous entries are combined into 85 parent compounds, all nine methods are scored on the same 12 programmes at the held-out 48 h, LinearTime uses its deterministic fit and Train Mean the mean of training treated profiles. For magnitude Precision@10 (Extended Data Fig. 5c), positives are the upper quartile of measured absolute responses (total positive mass 85/4); ties at the quartile boundary split the remaining positive mass equally, ties at rank ten split the remaining selection mass equally, and precision is the selected positive mass divided by ten. Direction accuracy (Fig. 4g) is the weighted fraction of the same top ten whose predicted and measured signs agree. Both are equal-weighted means over the 12 programmes, and paired 95% intervals use 2,000 whole-parent bootstrap resamples, shared across methods and programmes, with ranks, quartiles and selections recomputed in each resample.

#### 4.3 Measured temporal-structure statistics

The statistics $H$, $\Gamma$, $E_{\text{shared}}$ and $E_{\text{drug}}$ are defined in Methods. Parse-Epi lineages were named from marker enrichment of the two k-means clusters, using canonical epithelial (EPCAM, KRT8, KRT18, KRT19, KRT7, CDH1, CLDN4, MUC1) and myeloid (LYZ, LST1, TYROBP, FCER1G, AIF1, CTSS, PTPRC, CST3) markers catalogued in PanglaoDB and CellMarker 2.0[48, 49]. In L1000, plates with at least three passing DMSO wells are collapsed to plate means within projects that have at least two plates per time point, and projects are weighted equally. $\Gamma$ is the difference between the noise-corrected squared error of predicting a project's control change by no change and by the mean change of all other projects (leave-one-project-out). In Parse-Epi, each of the 20 random splits requires at least 50 cells per endpoint, half and lineage; half the sum of same-time inter-half mean squared errors estimates technical noise energy. All estimates are listed in Supplementary Table 1.

### Source Data

Source Data are organized by figure and panel, with readable Excel views and matching numerical CSV records. They contain the coordinates, visual encodings, intervals and statistics needed to reproduce each panel. Method definitions and scoring rules are given in Supplementary Notes 3 and 4 and Supplementary Tables 2–9.

### Supplementary Figures

#### Supplementary Fig. 1 | Temporal responses are repeatable across Parse-Epi wells and controls drift within lineages

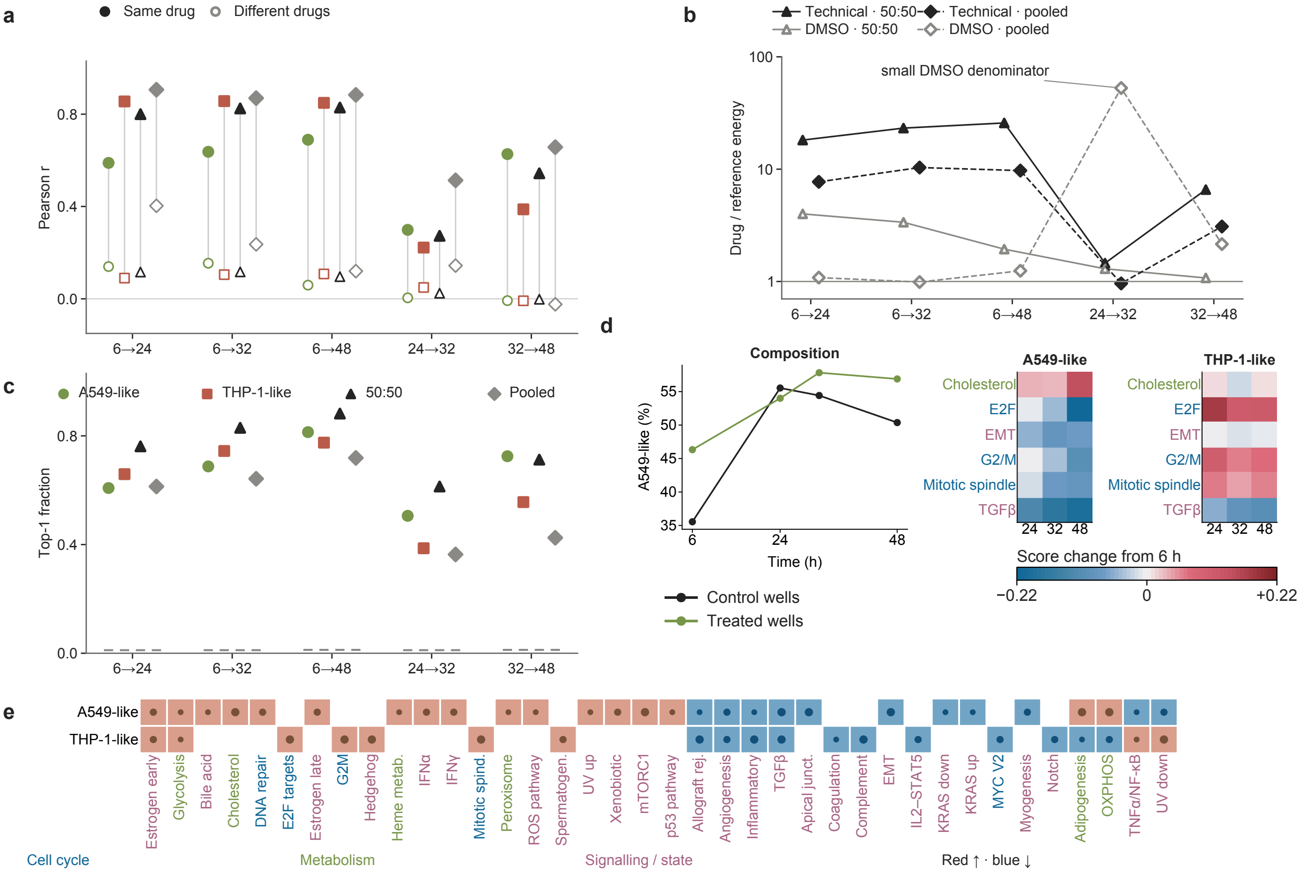



**Supplementary Fig. 1. Temporal responses are repeatable across Parse-Epi wells and controls drift within lineages.** **a**, Parse-Epi response changes are correlated between disjoint halves of the 24 barcoded wells for each drug entry. Filled and open symbols distinguish the same and different entries across five intervals. The four views show A549-like cells, THP-1-like cells, equally weighted lineages or pooled cells. Panels a–c summarize 20 technical splits of 88 drug entries ($n = 85$ parent compounds). **b**, Response-change energy is shown relative to technical noise in black and DMSO control drift in grey. Solid and dashed lines mark equally weighted lineages and pooled cells, respectively, on a logarithmic scale. **c**, Split-well identification scores how often a response change matches its own entry. Dashed ticks mark chance, $1/N$, for $N = 80$–$88$ candidate entries. **d**, Lineage composition and control-programme shifts are shown over time. Black and green lines track the fraction of A549-like cells in control and treated wells, and the heat maps show the change in mean programme score from 6 h in control wells (colour bar, $-0.22$ to $+0.22$). Red and blue indicate increases and decreases. **e**, Significant control-programme directions between 6 and 24 h are shown for each lineage. Red and blue indicate increases and decreases, circle area indicates effect-size tertile and blank tiles indicate Benjamini–Hochberg $q \geq 0.05$ (Methods).

### Supplementary Fig. 2 | The mechanism atlas maps classification scores and example programme trajectories

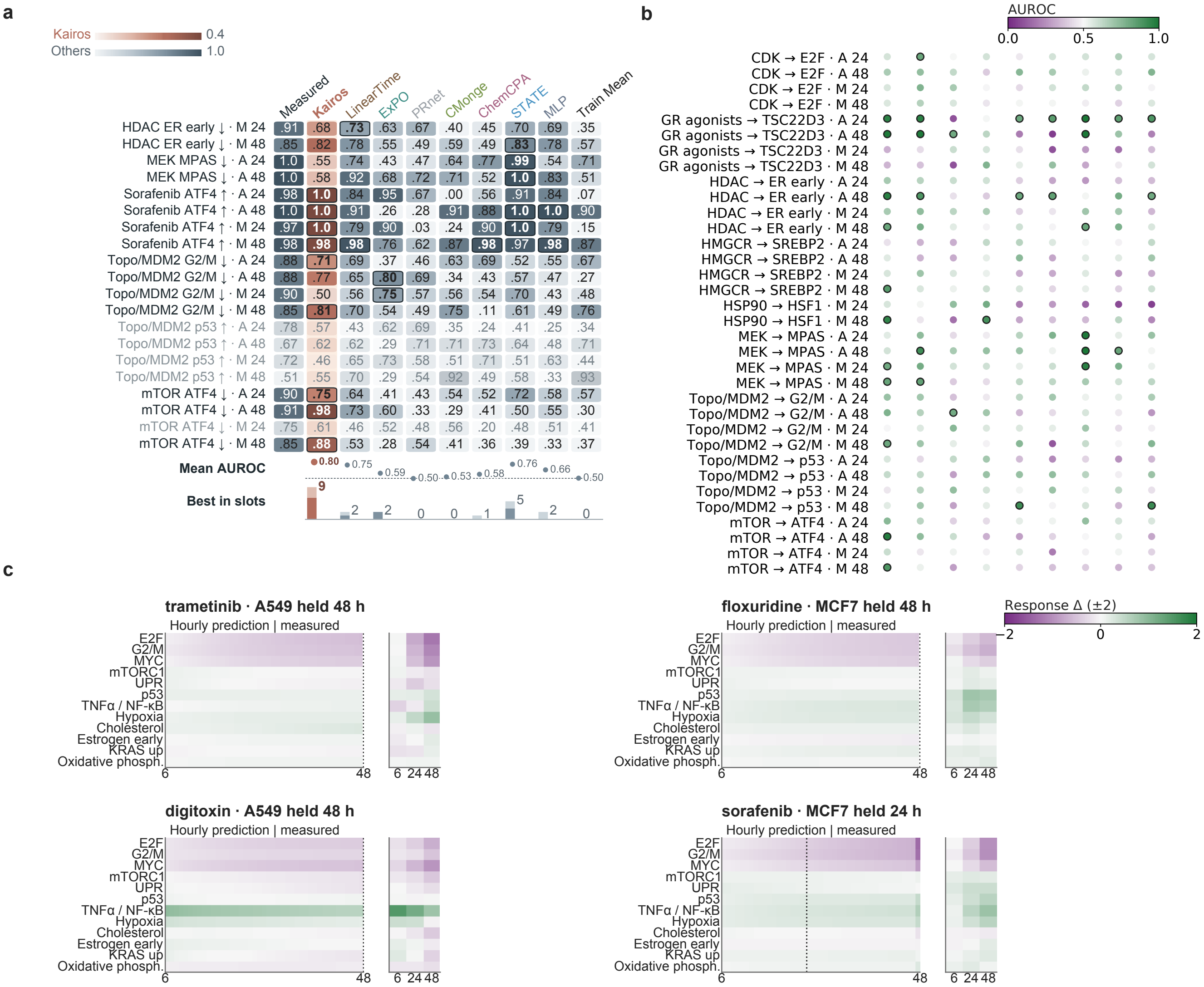



**Supplementary Fig. 2. The mechanism atlas maps classification scores and example programme trajectories.** **a**, AUROC is shown for measured responses and nine methods across all 20 LINCS L1000 mechanism–programme, cell line and time slots ($n = 269$ parent compounds; response readout). Colour shows AUROC. Outlines mark the best method or tied methods in slots with measured AUROC $\geq 0.80$; faded rows were not scored. The lower rows show mean AUROC and counts of sole and tied best scores over the 15 scored slots (Fig. 3e). **b**, AUROC is shown for nine literature-defined modules by cell line and withheld time. A and M denote A549 and MCF7 at 24 or 48 h; outlines mark AUROC $\geq 0.80$. **c**, Hourly Kairos trajectories show responses for four unmeasured parent compounds across 12 Hallmark programmes. Strips span 6–48 h; dots show measurements and dotted lines mark the withheld hour. Purple denotes decreases and green denotes increases.

### Supplementary Fig. 3 | The bulk atlas maps programme responses and half-change times

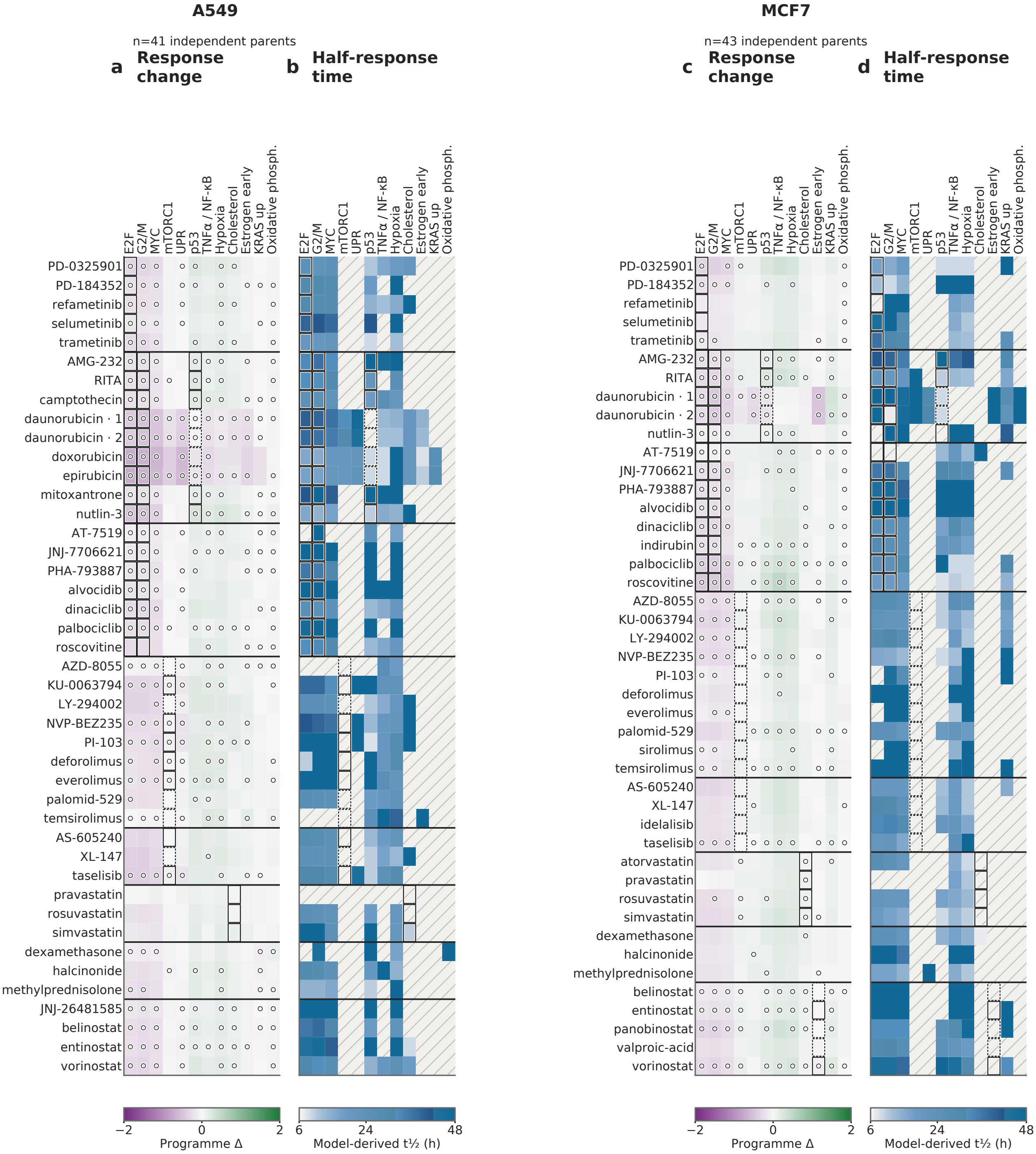



**Supplementary Fig. 3. The bulk atlas maps programme responses and half-change times.** **a**, The response readout, applied to the measured 24 h control, shows predicted 24 h programme responses $\Delta$ in A549 for 43 compound–fold rows ($n = 41$ parent compounds; four folds, three seeds). Purple and green mark negative and positive responses; rings show agreement with the measured sign in at least two of three seeds. Solid and dashed frames indicate expected-sign agreement in the majority or minority of seeds, respectively. **b**, Half-change times $t_{1/2}$ in hours are shown for the 6–48 h A549 trajectories in a. Grey hatching marks absolute predicted responses below the atlas median; times are derived from the model, not measured kinetics (Methods). **c**, Predicted 24 h programme responses are shown in MCF7 for 44 compound–fold rows ($n = 43$ parents). Colours and symbols follow a; suffixes distinguish source entries. **d**, Half-change times are shown for the MCF7 entries in c, with encodings as in b. The atlas spans eight mechanism classes and 12 Hallmark programmes ($n = 47$ unique parent compounds across both lines).

### Supplementary Fig. 4 | The Parse-Epi atlas maps drug programme responses and half-change times

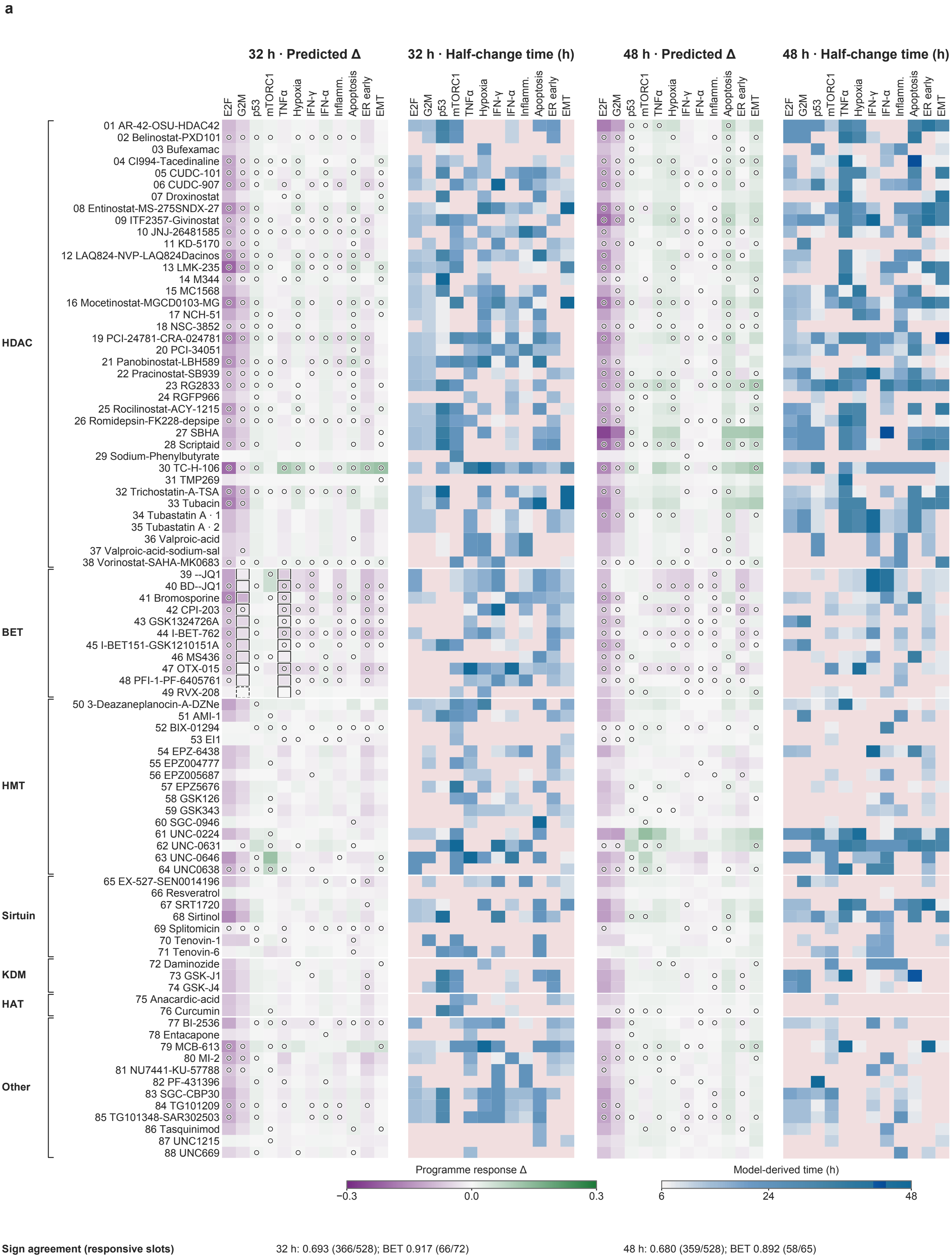



**Supplementary Fig. 4. The Parse-Epi atlas maps drug programme responses and half-change times. a**, The atlas shows forward-looking forecasts under the double hold-out for all 88 Parse-Epi drug entries ($n = 85$ parent compounds) and 12 Hallmark programmes. Rows group entries by epigenetic class, with number suffixes distinguishing source entries. The first pair of blocks shows the predicted programme response $\Delta$ and half-change time for the 32 h hold-out. The second pair shows the same quantities for the 48 h hold-out. Responses are relative to predicted same-time controls and summarized by the median across three seeds. Purple and green indicate negative and positive responses using the same scale at both times. Rings mark measured-sign agreement when the measured amplitude exceeds its median; solid and dashed frames in the 32 h BET rows indicate predictions that do or do not match the expected negative sign, respectively. Grey timing cells mark predictions below the programme-specific median absolute response. Half-change times are in hours on the 6–48 h curves (Methods). Among responsive slots, measured-sign agreement is 0.693 (366/528) at 32 h and 0.680 (359/528) at 48 h; for BET entries it is 0.917 (66/72) and 0.892 (58/65).

### Supplementary Fig. 5 | Ablation and comparison experiments

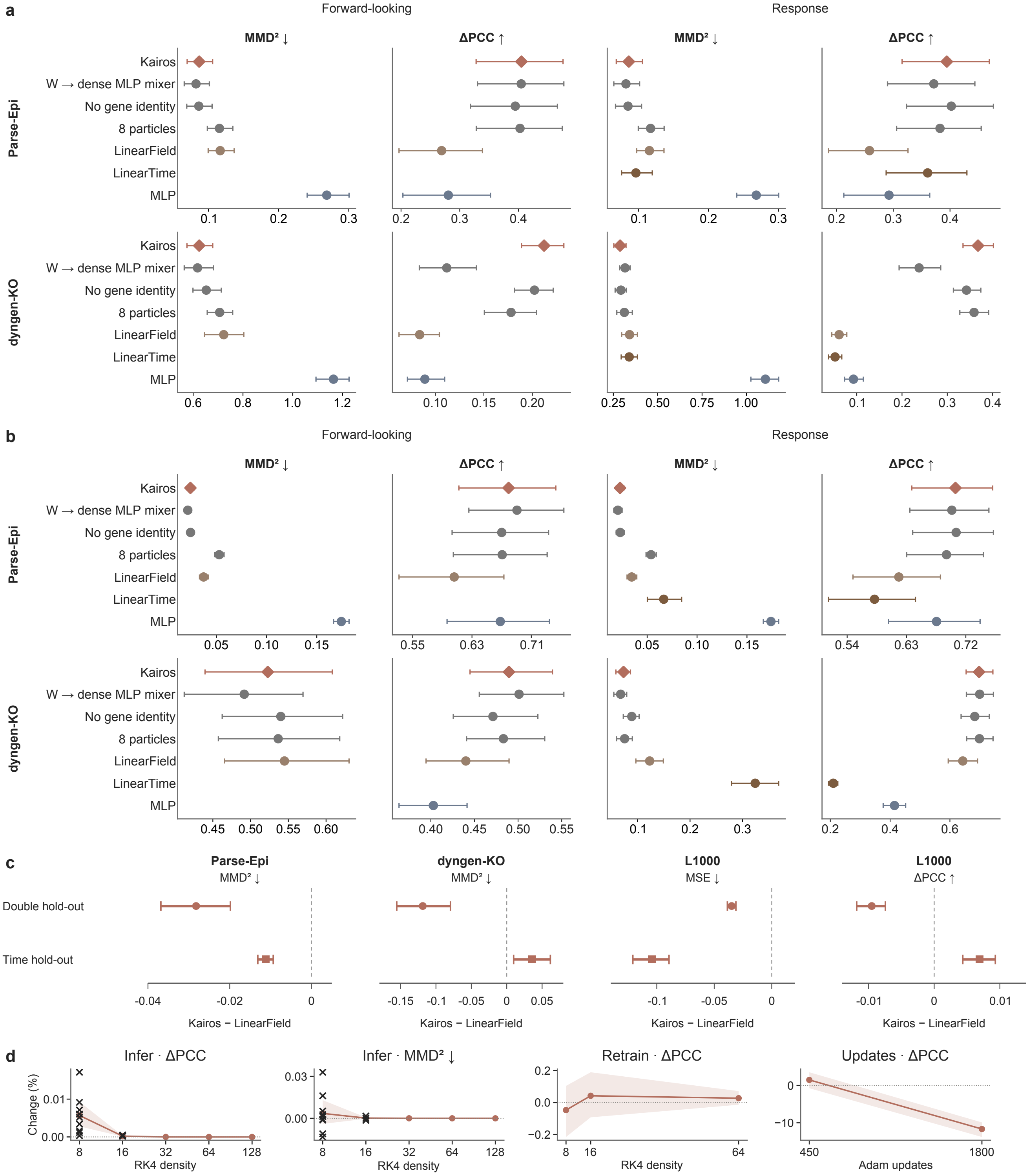



**Supplementary Fig. 5. Ablation and comparison experiments.** **a**, The double hold-out compares Kairos, model variants and reference baselines in Parse-Epi ($n = 85$ parent compounds) and dyngen-KO ($n = 9$ systems). Diamonds mark Kairos and bars 95% bootstrap intervals; panels show $\mathrm{MMD}^2$ and $\Delta$PCC under both readouts. Blanks mark unavailable scores and crosses mark runs exceeding the RK4 tolerance. Variants replace $W$ with a dense mixer, omit gene identity, use eight training particles or use LinearField with projected controls (Supplementary Note 1). **b**, The same variants and reference methods are evaluated in the time hold-out. Symbols and metrics follow a. **c**, The forward-looking comparison pairs Kairos and LinearField with the same Kairos-predicted control. Circles and squares show Kairos minus LinearField for the double and time hold-outs, respectively, for single-cell $\mathrm{MMD}^2$ and L1000 MSE and $\Delta$PCC ($n = 269$ and 2,931 parents, respectively). Bars show 95% paired bootstrap intervals; dashed lines mark zero. **d**, Response-readout sensitivity is shown for dyngen-KO as percentage changes from the default settings. Panels show $\Delta$PCC and $\mathrm{MMD}^2$ across inference densities and $\Delta$PCC across retraining densities and training budgets (Methods). Bands show 95% system-bootstrap intervals; crosses mark runs exceeding the half-step tolerance.

### Supplementary Fig. 6 | Interaction flow is reproducible across fits and follows simulated regulatory paths

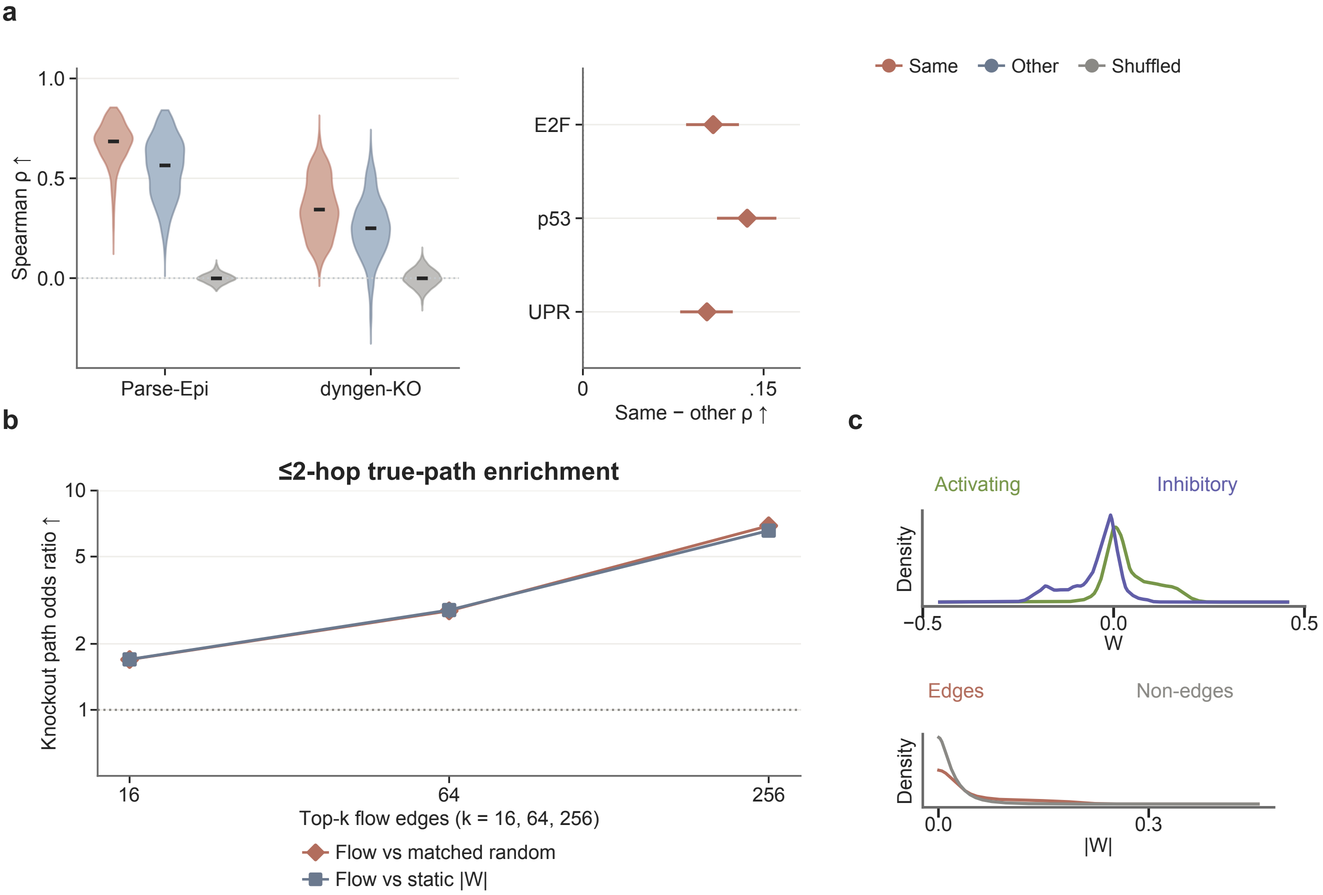



**Supplementary Fig. 6. Interaction flow is reproducible across fits and follows simulated regulatory paths.** **a**, Cross-seed Spearman correlations of source-gene flow are shown for Parse-Epi ($n = 85$ parent compounds) and dyngen-KO ($n = 9$ systems) under the forward-looking readout. Violins and medians distinguish the same perturbation, different perturbations and shuffled sources. At right, points show same-compound minus different-compound correlations for three Parse-Epi programmes; bars are 95% parent-bootstrap intervals. **b**, Top flow edges after a knockout are tested for enrichment on true directed paths within two steps of the knocked-out factor in dyngen-KO. Bars show 95% system-bootstrap intervals. Red diamonds and blue squares show odds ratios against receiver-matched random edges and static $|W|$ edges; the dotted line marks no enrichment. **c**, The learned matrix $W$ is examined against the simulated network. Density curves separate signed weights on activating and inhibitory edges in the upper panel and absolute weights on true edges and non-edges in the lower panel (Methods; Fig. 5a).

### Supplementary Fig. 7 | Kairos-GRN leads static network benchmarks by mean rank

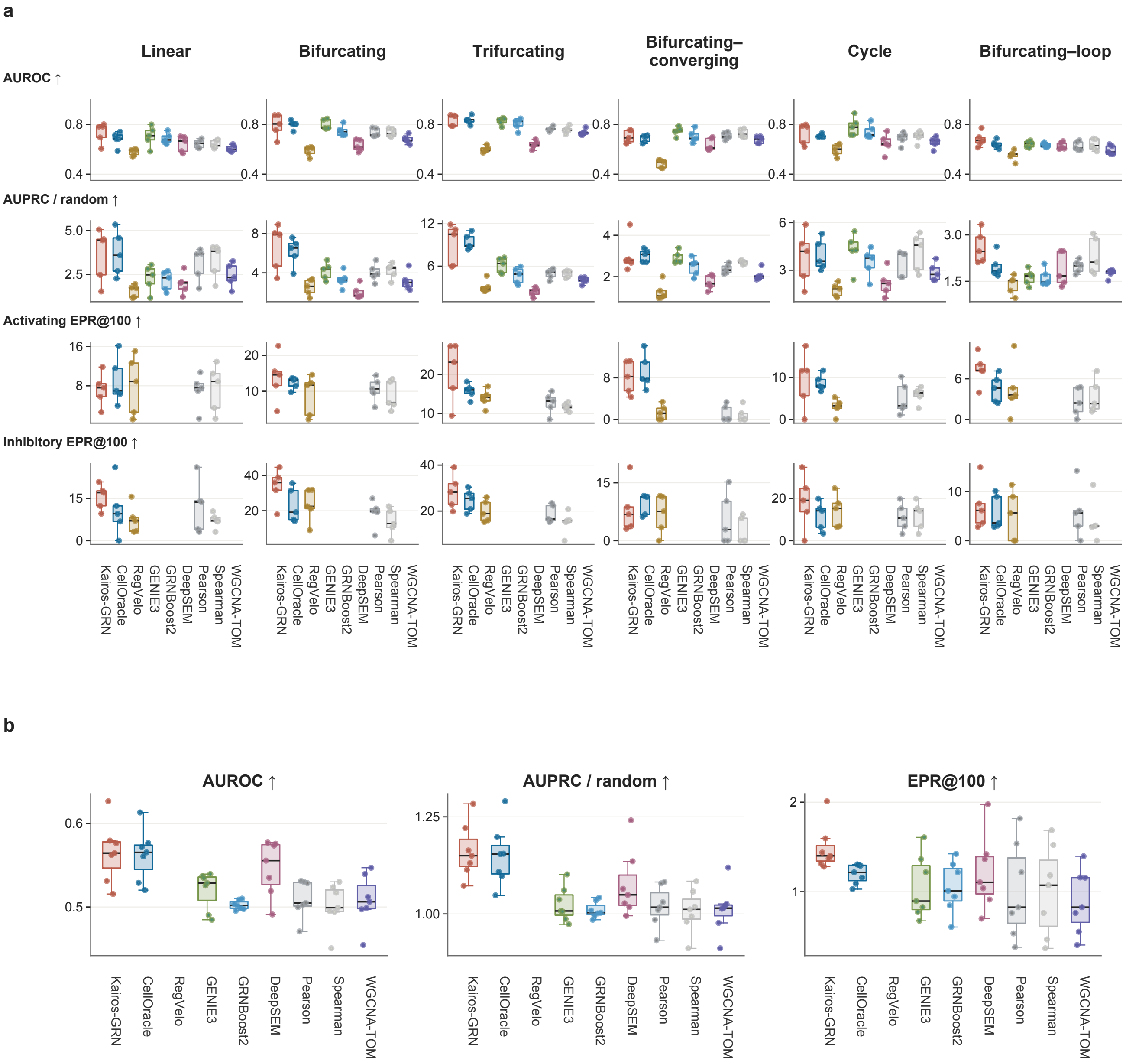


| | dyngen-static | | | | Experimental scRNA-seq | | | |
|---|---|---|---|---|---|---|---|---|
| | AUROC | AUPRC/rand | EPR+ | EPR− | AUROC | AUPRC/rand | EPR100 | |
| Kairos-GRN | 1.67 | 1.50 | 1.42 | 1.33 | 2.14 | 1.43 | 2.00 | 4m · 3m |
| CellOracle | 3.33 | 3.17 | 2.50 | 2.92 | 2.14 | 2.00 | 4.29 | 4m · 3m |
| RegVelo | 9.00 | 8.50 | 3.00 | 2.67 | | | | 4m |
| GENIE3 | 2.00 | 4.00 | | | 5.00 | 5.29 | 4.50 | 2m · 3m |
| GRNBoost2 | 4.50 | 6.33 | | | 5.86 | 5.86 | 4.50 | 2m · 3m |
| DeepSEM | 7.17 | 8.00 | | | 3.29 | 3.86 | 3.50 | 2m · 3m |
| Pearson | 5.67 | 4.33 | 4.08 | 3.42 | 5.29 | 5.43 | 5.14 | 4m · 3m |
| Spearman | 4.33 | 2.67 | 4.00 | 4.67 | 6.71 | 6.29 | 5.43 | 4m · 3m |
| WGCNA-TOM | 7.33 | 6.50 | | | 5.57 | 5.86 | 6.64 | 2m · 3m |

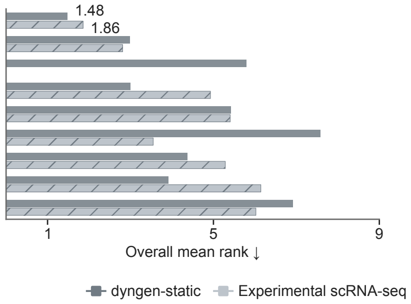


**Supplementary Fig. 7. Kairos-GRN leads static network benchmarks by mean rank.** **a**, Static network recovery is scored across six dyngen-static topologies ($n = 30$ networks, five per topology). Nine methods are evaluated by AUROC, AUPRC relative to random and activating and inhibitory EPR@100 where available. Points represent individual networks. Box centre lines show medians, boxes span the interquartile range and whiskers span the full range. **b**, Static network recovery is scored across $n = 7$ experimental scRNA-seq datasets using AUROC, AUPRC relative to random and EPR@100 for eight methods. Points are datasets; box elements follow a. Here Kairos-GRN and CellOracle use the same chromatin-accessibility base GRN as their prior, whereas the other methods use expression only (Supplementary Table 5); all methods score close to random on these data. **c**, Mean ranks (1 = best) are shown by metric and benchmark. Tiles summarize the topology or dataset ranks; hatching marks unavailable metrics and red outlines mark Kairos-GRN. Bars average ranks across available metrics, with labels giving the number of metrics included (Fig. 5b).
